# Human osteoblast differentiation shapes genome-wide glucocorticoid receptor responses through altered coregulator expression

**DOI:** 10.64898/2026.12.19.775484

**Authors:** Lucas Moeskops, Madeleine Hellemans, Candice Vanden Bussche, Onno Meijer, Stefan Prekovic, Dorien Clarisse, Karolien De Bosscher

**Affiliations:** VIB-UGent Center for Medical Biotechnology, Technologiepark-Zwijnaarde 75, Gent 9052, Belgium; Department of Biomolecular Medicine, Ghent University, Corneel Heymanslaan 10, Gent 9000, Belgium; Cancer Research Institute Ghent (CRIG), Corneel Heymanslaan 10, Gent 9000, Belgium; Department of Internal Medicine, Division Endocrinology, Leiden University Medical Center, Leiden, the Netherlands; Center for Molecular Medicine, University Medical Center Utrecht, Utrecht, The Netherlands

**Author notes:** Corresponding author: Karolien De Bosscher. Shared Senior Authorship (Stefan Prekovic, Dorien Clarisse, Karolien De Bosscher).

## Abstract

Osteoblasts are central mediators of glucocorticoid-induced osteoporosis, yet the molecular mechanisms underlying their cell-specific glucocorticoid receptor (GR) responses remain incompletely understood. Here, we established a steroid-free human osteoblast differentiation model to characterize osteoblast-specific glucocorticoid responses. Using hFOB1.19 cells, we demonstrated that glucocorticoid-free differentiation yields mature osteoblasts, while glucocorticoid supplementation suppressed matrix mineralization. Osteoblast differentiation enhanced glucocorticoid-induced GR-mediated transcriptional activity, despite similar chromatin accessibility changes in both cell states. Integration of the GR interactome and differentiation-associated transcriptome identified a GR coregulator module whose expression increased during osteoblast maturation and associated with enhanced GR transcriptional activity. Overexpression of the GR coregulator NCOA1 in precursor osteoblasts recapitulated this enhanced GR activity similarly as in differentiated osteoblasts, supporting a functional contribution of this module. Finally, public dataset analyses revealed that coregulator module expression predicted GR activity in healthy human samples. Together, our findings identify coregulator abundance as a determinant of cell state-specific glucocorticoid signaling.

## Introduction

Glucocorticoids (GCs) are widely prescribed drugs for the treatment of inflammatory and auto-immune disorders such as asthma and rheumatoid arthritis, respectively (*1–5*). However, their therapeutic benefit is inseparable from a broad spectrum of adverse effects, of which skeletal damage is among the most consequential. Bone loss begins within weeks after therapy initiation, and bone fracture risk rises significantly within three to six months (*1*). The magnitude of this risk depends on GC type and dose, duration of exposure and the underlying disease context, rendering GC-induced osteoporosis (GIO) a prevalent and unresolved clinical challenge (*1*, *4*, *6*). Anti-resorptive therapies such as Denosumab (anti-RANKL monoclonal antibody) or bone-forming agents such as Teriparatide (recombinant parathyroid hormone) are clinically used to limit GIO, but do not fully restore bone formation and insufficiently tackle bone pain (*4*, *7*, *8*).

The pathogenesis of GIO is multifactorial and involves GC signaling across the entire bone microenvironment (*1*, *4*). Early effects of GC exposure involve a transient increase in osteoclast activity, resulting in accelerated bone resorption. In contrast, chronic exposure predominantly suppresses new bone formation through a sustained inhibition of osteoblast proliferation, impaired differentiation, and a reduced expression of bone-forming genes. Collectively, these effects culminate in a reduction of both bone quality and quantity and place the osteoblast and its perturbed function at the core of GIO pathophysiology.

Upon GC exposure, human osteoblast cells typically show enhanced matrix mineralization, hereby poorly reflecting the bone loss observed in patients with GIO, whereas primary rodent osteoblasts recapitulate the inhibitory effect seen *in vivo* (*9*). This discrepancy is commonly attributed to species differences but concomitantly points to limitations of human osteoblast cell models, especially for glucocorticoid receptor (GR)-focused research purposes. *In cellulo* models include bone marrow-derived stromal stem cells, induced pluripotent stem cells, and immortalized osteoblast cell lines such as hFOB1.19. While stem cell-based systems offer physiological relevance, they are often heterogeneous, difficult to differentiate, and experimentally variable across donors. The hFOB1.19 cell line provides a tractable alternative, yet these are still precursor osteoblast cells. To achieve clinically relevant insights, mature osteoblasts are most relevant, as they deposit the mineralized matrix that forms mature bone. Differentiation protocols for hFOB1.19 and other osteoblast cell models exist but frequently require high doses of the synthetic GC dexamethasone (Dex), thereby unavoidably perturbing endogenous GR signaling (*9–16*). Resolving osteoblast-intrinsic GR signaling ideally requires a human model that operates under physiological conditions without a GC memory, a tool that was still lacking (*9*).

The GR is a ubiquitously expressed ligand-activated nuclear receptor that mediates physiological and pharmacological effects of GCs. Upon ligand binding, GR regulates the expression of hundreds of genes involved in metabolism, immunity, differentiation, and tissue homeostasis via diverse gene activation and repression mechanisms. Despite this diversity, GR elicits remarkably tissue-type-, cell-type-, and cell-state-specific transcriptional responses (*2*, *3*, *9*, *17*). This context dependence is not solely determined by the receptor itself, but also by the regulatory environment in which it operates. Genome-wide studies have shown that GR binds predominantly to chromatin regions that are already accessible and whose accessibility is established by lineage-determining transcription factors (*18*). In addition, GR lacks intrinsic enzymatic activity and therefore relies on the recruitment of coregulators and chromatin-remodeling complexes to influence its downstream effect in terms of transcriptional output. Consequently, changes in cellular identity and differentiation state can profoundly alter GR function. Understanding how osteoblast differentiation shapes the regulatory environment that governs GR activity may therefore provide important insight into the mechanisms underlying GC action in bone tissue (*9*, *10*, *17*, *19*).

Here, we established an osteoblast differentiation framework that utilizes minimal osteogenic media to differentiate hFOB1.19 cells into mature, mineralizing osteoblasts without exogenous GCs, hereby enabling characterization of osteoblast-specific GR responses independent of GC exposure. Using this model, we map GR signaling in undifferentiated precursors compared to differentiated osteoblasts and reveal that differentiation reshapes GR-driven transcriptional programs through altered coregulator expression.

## Results

### Treatment of hFOB1.19 with a steroid-free differentiation cocktail supports matrix mineralization and yields mature osteoblasts on day 14

hFOB1.19 cells are a widely used cell model to study human osteoblast biology, including the differentiation process (*10*, *13–16*). However, commonly applied differentiation protocols rely on supraphysiological temperature (39 °C) or GC supplementation (Dex, 10 nM – 1 µM) and frequently result in limited matrix mineralization. We therefore established a steroid-free osteoblast differentiation protocol that operates under physiological conditions and yields robust mineral deposition. In this method (**Fig. 1A**), hFOB1.19 cells are seeded and left to grow to confluency in growth medium (day -3 to day 0). The medium is switched to steroid-free minimal osteogenic differentiation medium (SF-MOD) and is refreshed every 2-3 days. The SF-MOD cocktail contains charcoal-treated serum (CTS) to avoid presence of steroid-hormones and lipophilic molecules, whilst preserving serum proteins and water-soluble vitamins. Ascorbic acid (Vitamin C) is added to support the deposition of a collagenous matrix, and ß-glycerophosphate donates inorganic phosphorus essential for bone-mineral formation (*20*). We monitored matrix mineralization over time using the well-established Alizarin Red S (ARS) staining (*13–15*), which revealed a progressive and homogeneous increase in mineral-associated staining over time, appearing initially as discrete puncta and developing into larger mineralized regions (**Fig. 1B**). Quantification of ARS dye following elution confirmed the time-dependent increase in mineral deposition (**Fig. S1B**), with significant increases from day 7 onward, that reached a plateau between days 11 and 18 and showed a further increase on day 21. These results demonstrate that SF-MOD differentiation, under physiological conditions, is sufficient to induce robust matrix mineralization.

**Figure 1.**
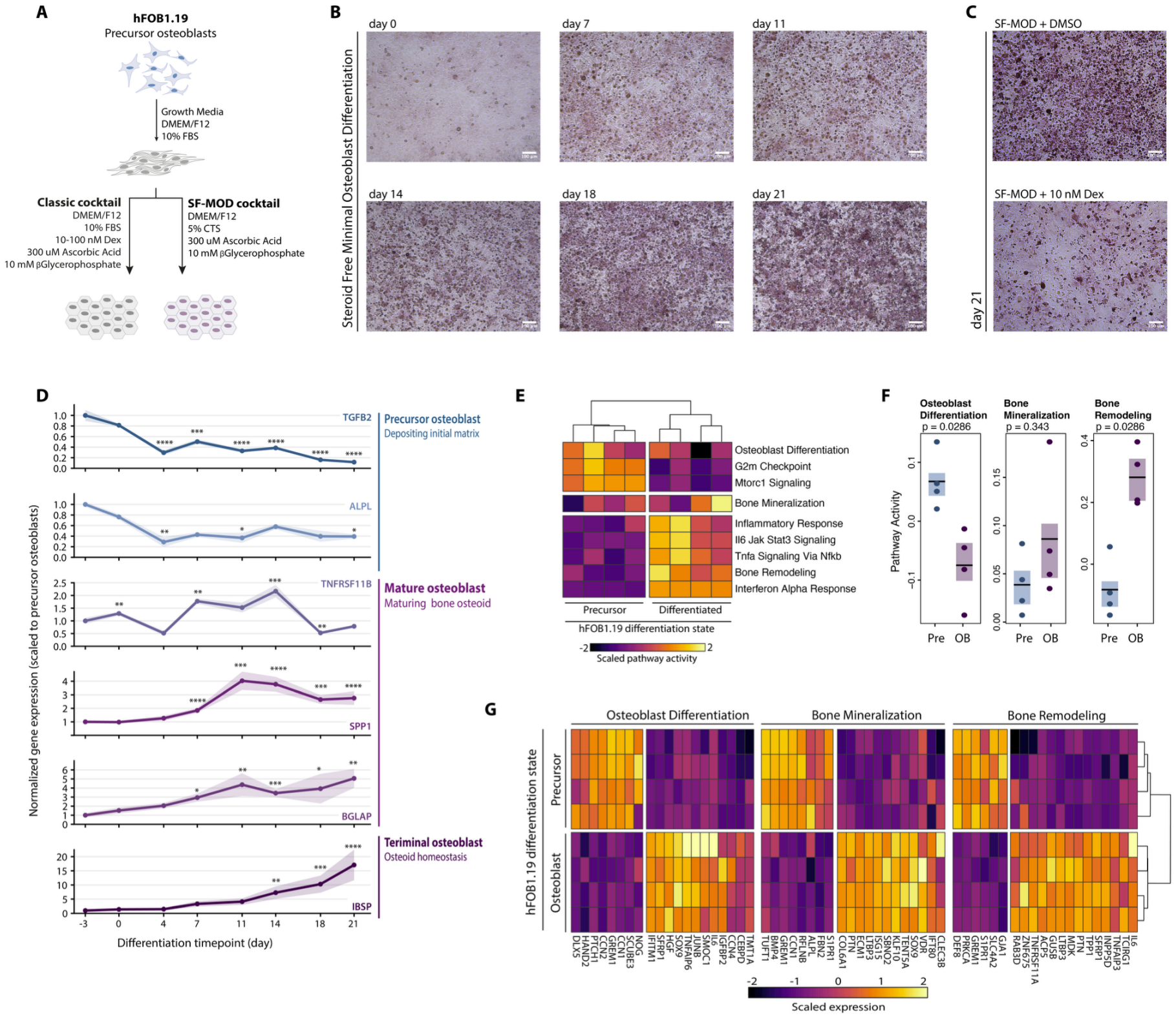
Steroid-free differentiation supports matrix mineralization and osteoblast maturation by day 14. (**A**) Overview of the differentiation protocol, showing a classic steroid-containing cocktail (left) and the SF-MOD (steroid-free and minimal osteoblast differentiation) cocktail used in this study (right). hFOB1.19 precursor osteoblasts are seeded on day -3 and left to grow confluent until day 0 in standard growth media. Hereafter, the media is replaced with SF-MOD (on day 0) and replaced every 2-3 days. (**B**) Brightfield images (scale bar = 10 µm) of mineralized monolayers following Alizarin Red S (ARS) staining (n=3) at indicated time points from confluent precursors (day 0) to mineralized monolayers (day 7 to 21). One representative brightfield image is shown per time point. (**C**) Brightfield images of mineralized monolayers of hFOB1.19 cells differentiated in SF-MOD (top) and its equivalent supplemented with 10 nM Dex (bottom) (n=4). One representative brightfield image is shown per condition and time point (scale bar = 10 µm). (**D**) Time-course RT-qPCR of canonical osteoblast differentiation markers across the differentiation protocol analyzed in CFX Maestro software with *YWHAZ*, *HPRT1*, and *PPIA* as reference genes. Data were represented as mean ± SEM in ribbon format, with day -3 representing precursor osteoblasts (n=4). (**E**) Pathway activity analysis of selected gene sets related to cell cycle, inflammation, and osteoblast function as identified by RNA-seq of differentiated (day 14) versus precursor osteoblasts (both cultured devoid of steroids), showing mean pathway activity score per biological replicate (n=4). (**F**) Pathway activity score for several osteoblast-related gene sets identified in E. Data are represented as boxplots, with each biological replicate represented as a dot (n=4). (**G**) Heatmap of top variable, statistically significant genes from osteoblast-related gene sets in F (cutoff: p_adj_ < 0.05; n=4). Statistical analysis was performed in GraphPad Prism 10, using one-way ANOVA with Dunnett’s post-hoc testing (C, D) or using Wilcoxon rank-sum testing (F). RNAseq data were analyzed in RStudio using DESEQ2 (E-G). Statistical abbreviations: ns, not significant; * : p < 0.05, ** : p < 0.01, *** : p < 0.001, **** : p < 0.0001.

Even though GCs were not required to induce hFOB1.19 differentiation, we did examine how Dex impacts the osteoblast cell viability as well as the differentiation process. We found that 72h of Dex treatment, regardless of whether low or high concentrations (10 nM -10 µM) were used, did not reduce the osteoblast cell viability, neither in the precursor stage nor after 14 days of differentiation (**Fig. S1E**). To study the impact of Dex on the differentiation, hFOB1.19 cells were differentiated in the presence of 10 nM Dex, a concentration at the lower end of what is typically used in conventional osteogenic differentiation protocols (*13–15*). We revealed using ARS staining that prolonged Dex exposure strongly impaired matrix mineralization at day 21 (**Fig. 1C**), with inhibitory effects already appearing at day 7 (**Fig. S1C-D**) and increasing over time. Together, this shows that Dex strongly inhibits hFOB1.19 differentiation and substantiates why Dex supplementation was not pursued further.

Besides assessing matrix mineralization, we characterized the differentiation status of hFOB1.19 cells in a complementary way by examining the expression of canonical osteoblast markers by RT-qPCR across the differentiation time course (**Fig. 1D**). *TGFB2* (transforming growth factor beta-2) was included as an early marker as it initiates osteoblast differentiation but then decreases again to permit terminal maturation, while *ALPL* (alkaline phosphatase) served as an early-to-intermediate differentiation marker (*10*, *21*, *22*). Markers of more mature osteoblasts included *TNFRSF11B* (osteoprotegerin), a general indicator of osteoblast function and bone homeostasis, and *SPP1* (osteopontin), which is associated with mature osteoblast phenotypes (*10*, *23*, *24*). Late-stage differentiation markers included *BGLAP* (osteocalcin) and *IBSP* (integrin binding sialoprotein), which are initially expressed at low levels but are strongly induced during later stages of differentiation (*22*, *25*). Consistent with these roles, *TGFB2* and *ALPL* expression showed a pronounced and continuous decrease over the course of differentiation. *TNFRSF11B* expression largely increased during differentiation and reached its maximum at day 14. *SPP1* and *BGLAP* expression increased progressively and both largely reached a plateau from day 11 onward. Finally, *IBSP* expression was significantly increased from day 14 and continued to rise until the endpoint (day 21). Together, our time course experiments (**Fig. 1B,D**) confirm that a mature osteoblast phenotype is reached minimally after 11 days and most consistently after 14 days of SF-MOD differentiation of hFOB1.19 cells.

### Osteoblast differentiation is characterized by a rearrangement of osteoblast pathway activities

To define global gene expression changes during the transition of precursor osteoblasts (basal hFOB1.19 cells) to differentiated osteoblasts (differentiated to day 14), transcriptomic profiling was performed on both cell states. Cells were cultured in respective growth media with charcoal-treated serum (CTS) and SF-MOD media. Differential expression analysis identified 460 upregulated genes (log_2_FC ≥ 1, p_adj_ < 0,05) and 226 downregulated genes (log_2_FC ≤ -1, p_adj_ < 0,05) (**Fig. S1E**). Pathway activity analysis revealed coordinated pathway-level remodeling during differentiation (**Fig. 1E**). Cell cycle-associated programs, including the *G2/M checkpoint*, as well as *MTORC1 signaling*, showed consistently reduced activity across all four biological replicates. In contrast, pathways linked to inflammation such as *Inflammatory response, IL6 Jak-Stat3 signaling*, *TNFα Signaling via NFκB*, and *IFNα response* were consistently increased. Interestingly, bone-related pathways showed no unified trend. Focused analysis of bone-related gene sets however showed that *osteoblast differentiation* was overall reduced (p = 0.0286), *bone mineralization* was non-significantly altered (p = 0.343), and *bone remodeling* was enriched upon differentiation (p = 0.0286) (**Fig. 1F**). As all bone-related gene sets comprised both up-and downregulated genes (**Fig. S1J**); the heatmap of the most strongly regulated genes within these pathways also revealed target-dependent expression dynamics (**Fig. 1G**). For example, while *CCN1* and *CCN2*, members of the CCN family of matricellular proteins, were downregulated following differentiation, *CCN4* was upregulated, indicating a shift in the growth factor landscape. Several transcription factors were also differentially regulated, with *SOX9*, *CEBPD*, *CEBPB*, and *KLF10* showing increased expression after differentiation, whilst *DLX5* showed decreased expression (**Fig. 1G**). Together, our results confirm that at day 14 hFOB1.19 cells underwent pathway rearrangements compared to the precursor cells, supporting a differentiated and mature phenotype.

### Osteoblast differentiation state shapes GR signaling by increasing GR-mediated gene activation

To study whether Dex differentially impacts the transcriptome of precursor and differentiated osteoblasts, we treated osteoblasts in both cell states for 6 h with 100 nM Dex or vehicle (**Fig. 2A**). Principal component analysis (PCA) showed that the primary source of variance was differentiation state (PC1, 82%), although Dex treatment also clearly separated the samples (PC2, 11%) (**Fig. 2B**). A heatmap of the most variable genes across the Dex versus DMSO contrasts in precursors (PRE) and differentiated osteoblasts (OB) revealed four major gene clusters (**Fig. 2C**). Interestingly, the third cluster showed the largest Dex-effect as it compromised genes that are upregulated to a much higher extent in the differentiated osteoblasts compared to the precursors. Subsequent differential expression analysis further supported state-dependent Dex responses (**Fig. 2D,E**, **Fig. S2A,B**). Indeed, in precursor cells, 34 genes were upregulated and 12 downregulated (**Fig. 2D**), whereas in differentiated osteoblasts, 75 genes were upregulated and 22 downregulated (**Fig. 2E**). Besides the number of targets, also the foldchange of classic GR target genes such as *TSC22D3 (*GILZ), *FKBP5*, and *ZBTB16* was elevated. Consistent herewith, analysis of the interaction term, which probes genes regulated by cell state and treatment, identified 12 Dex-induced genes with significantly higher expression folds in osteoblasts compared to precursors (**Fig. S2C**), with *TSC22D3* and *MT1E* being most significant.

**Figure 2.**
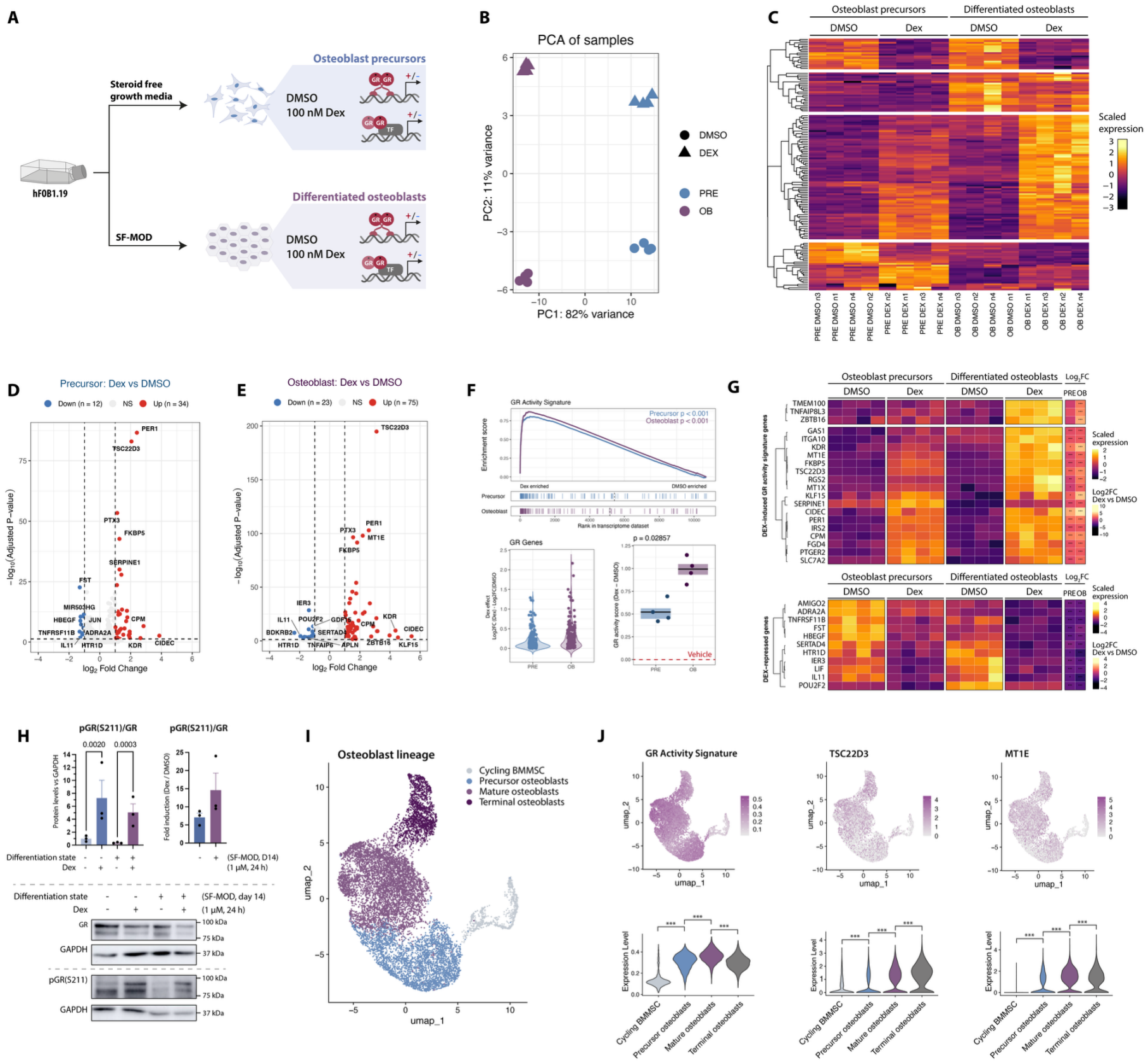
Glucocorticoid receptor activity is enhanced during osteoblast differentiation. (**A**) Methodology overview. hFOB1.19 precursor cells or cells differentiated in SF-MOD until day 14 were treated for 6h with vehicle or Dex (100nM), followed by transcriptomic analysis. (**B**) Principal Component Analysis (PCA) of transcriptomics setup (n=4) with nodes colored based on differentiation state and node shape based on treatment. (**C**) Heatmap of top variable genes in Dex:DMSO contrast (n=4). (**D, E**) Volcano plot of Dex:DMSO contrast in (**D**) precursor osteoblasts or (**E)** differentiated osteoblasts (n=4). (**F**) Gene Set Enrichment Analysis (GSEA) of (top) of GR activity signature genes in precursor osteoblasts (blue) and differentiated osteoblasts (purple). (bottom left) Dex effect in the GR activity signature genes for precursor (PRE, blue) and differentiated (OB, purple) osteoblasts. Mean GR activity score (bottom right) for GR activity signature abs(Dex-DMSO) (n=4) for precursor (PRE, blue) and differentiated osteoblasts (OB, purple). (**G**) Heatmap of top significantly regulated genes (n=4). (**H**) Western blot analysis of (bottom) GR protein levels and GR phosphorylation at Serine 211, with GAPDH serving as loading control. Quantification of pGR(Ser211)/GR protein levels (top left), and the fold induction (Dex/DMSO) of pGR(Ser211)/GR (top right) (n=3). (**I)** UMAP representation of the osteoblast lineage from public single-cell RNA-sequencing data, highlighting the progression of cellular states during osteoblast differentiation. (**J**) UMAP (top) and violin plot (bottom) representations of single-cell gene expression scores for the *GR activity signature*, *TSC22D3* and *MT1E*. Violin plots are stratified by the osteoblast differentiation stages defined in panel I (BMMSCs, bone marrow mesenchymal stem cells). (D, E, H) RNA-seq data were analyzed in RStudio using DESEQ2 (B-G), genes were termed significant if padj<0.05 (G). GSEA statistics were calculated with fGSEA (F) Statistical analysis was performed in GraphPad Prism 10, using one-way ANOVA with Dunnett’s post-hoc testing (H), or in Rstudio using Wilcoxon rank-sum testing (F). Single-cell data were analysed with the Seurat package (I-J). Statistical abbreviations: ns, not significant; * : p < 0.05, ** : p < 0.01, *** : p < 0.001, **** : p < 0.0001.

### Differentiation increases GR activity at both the level of individual genes and gene sets

The enhanced transcriptional response in differentiated osteoblasts prompted further investigation of GR-mediated gene activation. To this end, we used the well-established *GR activity signature* (*26*), comprised of 253 Dex-responsive genes across a wide range of cell types, and performed gene set enrichment analysis (GSEA). We found that the *GR activity signature* was significantly enriched in both precursors and osteoblasts, with highly overlapping running enrichment profiles, indicating conserved relative ranking of the genes within this signature (**Fig. 2F**, top). However, further analysis of the Dex effect (|Dex-DMSO|) at the individual target gene level revealed an increased magnitude of induction in differentiated osteoblasts (**Fig. 2F**, bottom left). The latter was confirmed by pathway activity-based scoring, with significantly higher GR activity in differentiated osteoblasts (p = 0.029) (**Fig. 2F**, bottom right).

A complementary heatmap that focused on Dex-responsive genes further highlighted the distinct regulatory patterns across cell states (**Fig. 2G**, **Fig. S2A-B**). While the Dex-driven induction of most GR target genes was potentiated by differentiation, a subset of genes including PER1, PTGER2, and IRS2 experienced no potentiated effect and their induction remained stable (**Fig. 2G**, top). In contrast, Dex downregulated genes such as IL11, TNFRSF11B, and POU2F2 where not altered by differentiation (**Fig. 2G**, bottom). Pathway analyses corroborated that Dex responses can be shaped by differentiation state (**Fig. S2D**). GSEA showed osteoblast-specific enrichment of *WNT/β-catenin signaling* following Dex treatment, whereas *TNFα/NF-κB response* pathways displayed comparable enrichment in both precursors and differentiated osteoblasts (**Fig. S2E**). These findings suggest that differentiation selectively remodels Dex-responsive growth and differentiation pathways while preserving inflammatory signaling responses.

As enhanced GR transcriptional activity was associated before with elevated phosphorylation of Ser211 (27), we performed Western analysis to validate our findings at the protein level. We found that osteoblast differentiation slightly, but non-significantly decreased total GR protein levels (**Fig.1H**, **Fig. S2F,G**). In both cell states, 24 h Dex treatment reduced GR protein levels (**Fig. S2D-E**), a well-characterized response known as homologous downregulation (*28*, *29*), and induced GR phosphorylation at Ser211 (**Fig. 2H**). Quantification of the pGR(S211)/GR ratio revealed a markedly stronger response in differentiated osteoblasts, increasing from a 7-fold induction in the precursors to a 14-fold induction in the differentiated osteoblasts (**Fig. 2H**).

Altogether, our data support that osteoblast differentiation increased the transcriptional throughput of GR, corroborated by enhanced GR Ser211 phosphorylation.

### Single-cell analysis identifies stage-specific glucocorticoid receptor activity across the osteoblast lineage

To examine whether cell stage-specific GR activity is recapitulated in human bone, three publicly available single-cell RNA-sequencing samples were integrated into a single atlas (**Fig. 3SA**). Following removal of contaminating cell populations (**Fig. 3SB**), reclustering identified four osteoblast-lineage populations: cycling BMMSCs (bone marrow mesenchymal stem cells), precursor osteoblasts, mature osteoblasts, and terminal osteoblasts, defined based on established proliferation- and bone-associated marker expression profiles (**Fig. 2I** and **Fig. 3SC,D**). GR activity scores were subsequently calculated for each cell and revealed a marked increase from cycling BMMSCs to precursor osteoblasts (**Fig. 2J**). This was followed by a further increase in mature osteoblasts and a decline in terminal osteoblasts. Expression of the GR target genes *TSC22D3* and *MT1E*, previously identified as the most significantly regulated during osteoblast differentiation in hFOB1.19 (**Fig. S2C**), similarly increased across osteoblast lineage progression (**Fig. 2J**).

**Figure 3.**
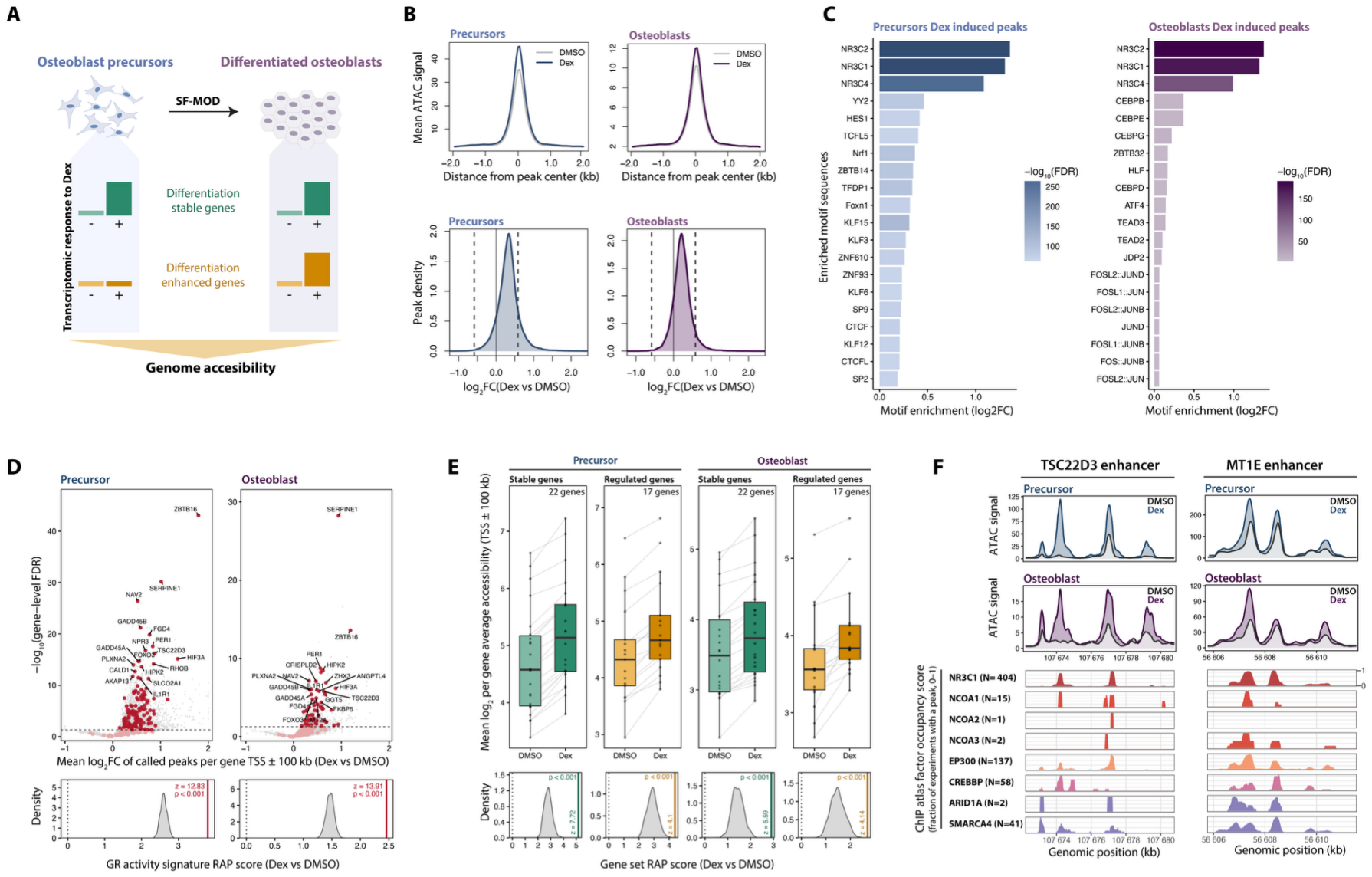
Dex increases chromatin accessibility at both transcriptionally responsive and non-responsive loci, irrespective of osteoblast cell state. **(A)** Graphical overview of the ATAC-seq study design. Osteoblast precursors and SF-MOD differentiated osteoblasts (day 14) were treated with Dex (100 nM, 2 h) before ATAC-seq profiling (n = 2). Dex-induced accessibility gains were assessed first as a whole and subsequently at differentiation-stable genes (induced by Dex in both cell states) and differentiation-enhanced genes (only Dex-mediated gene induction in the differentiated state). (**B**) Mean ATAC signal centered on accessible peaks (top) for precursors (left) and osteoblasts (right) under DMSO and Dex treatment. Peak accessibility density distributions (bottom) are shown for Dex vs DMSO. The dashed line at abs(log_2_FC) of 0.58 shows the cutoff for enrichment analysis. (**C**) Enriched sequence motifs identified in Dex-enriched peaks using the JASPAR Motif database 2024 (FDR < 0.05). (**D**) Volcano plots (top) showing gene-level aggregated accessibility enrichment +/- 100 kb of TSS, i.e. in the vicinity of these genes. Loci in the GR activity signature are highlighted in red for the precursor and osteoblast cell states (Dex vs DMSO, FDR < 0.05, n = 2). Density distribution (bottom) of Regulatory Accessibility Potential score (RAP). The grey curve depicts the distribution of RAP scores of 1000 random gene signatures matched for the number of linked peaks per gene. The colored line denotes the RAP score of the GR activity signature; z = (observed − mean of random sets) / SD of random sets. (**E**) Boxplot (top) showing chromatin accessibility +/- 100 kb of the transcription start site (TSS) of differentiation-stable and differentiation-enhanced genes. Density distribution (bottom) of RAP score. Color coding as in D, but in this case the colored lines denote the observed RAP score of the gene subsets (differentiation stable or unique). (**F**) Composite tracks showing the *TSC22D3* (left) and *MT1E* (right) enhancer regions. Mean ATAC-seq signal is displayed for precursor and differentiated osteoblast cells treated with DMSO or Dex, together with factor occupancy profiles derived from ChIP-Atlas datasets for GR, NCOA1-3, EP300, CREBBP, ARID1A, and SMARCA4. The number and fraction of independent ChIP-seq datasets reporting factor binding at each genomic position (0=not present in any dataset, 1 = present in all datasets). ATACseq data were analysed with limma, peaks were annotated using ChIPSeeker.

Together, these findings indicate that GR activity is dynamically regulated during osteoblast differentiation and peaks during osteoblast maturation in primary human osteoblast cells.

### GR activation increases chromatin accessibility in osteoblasts irrespective of cell state

To investigate whether enhanced GR-mediated gene activation following osteoblast differentiation is linked to increased chromatin accessibility, ATAC-seq was performed in precursor cells and differentiated osteoblasts following Dex treatment (100 nM, 2h) (**Fig. 3A**). We showed that Dex induced a global increase in chromatin accessibility in both cell states, as evidenced by the mean ATAC-seq signal centered on called peaks (**Fig. 3B**, top). Consistent with this observation, most loci exhibited increased accessibility, whereas only a small subset displayed reduced accessibility (**Fig. 3B**, bottom). Motif enrichment analysis of Dex-induced peaks identified significant enrichment of predominantly NR3C1 (GR), NR3C2 (MR), and NR3C4 (AR) motifs in both precursors and differentiated osteoblasts (**Fig. 3C**), reflecting the shared DNA-binding motif of these nuclear receptors (*30*). In contrast, regions exhibiting reduced accessibility following Dex treatment were enriched for AP-1 family motifs, including BATF3, ATF3, FOS, and JUN, in both precursors and osteoblasts (**Fig. S4A**). Dex-induced accessible regions displayed highly similar genomic distributions in precursors and osteoblasts (**Fig. S3B**), and were predominantly located within intronic, promoter, and other intragenic regions, consistent with previous ATAC-seq studies (*31–34*). We next performed differential accessibility analysis aggregated to loci (+/- 100 kb to the transcription start site) specifically for the full *GR activity signature* and revealed strong enrichment near the loci of Dex-responsive genes (**Fig. 3D**, top). The Dex-induced accessibility at GR activity signature loci was also significantly higher than in random gene sets in both precursors (RAP z = 12.83, p < 0.001) and differentiated osteoblasts (RAP z = 13.91, p < 0.001) in a similar manner (**Fig. 3D**, bottom). Summarized, Dex promotes chromatin accessibility irrespective of osteoblast cell state.

Differential accessibility analysis aggregated to gene loci identified *ZBTB16* as one of the most strongly Dex-responsive loci in both precursor cells and differentiated osteoblasts (**Fig. 3D**). Despite comparable gains in chromatin accessibility, Dex robustly induced *ZBTB16* transcription only in differentiated osteoblasts, whereas precursor cells showed little transcriptional response (**Fig. 2G**). To determine whether this behavior extended beyond a single locus, we classified *GR Activity Signature* genes into differentiation-stable genes, induced in both cell states to a similar extent, and differentiation-enhanced genes, induced strongly in osteoblasts but lacking a significant response in precursors (**Fig. S4D**). As expected, loci associated with differentiation-stable genes exhibited increased chromatin accessibility following Dex treatment in both cell states (RAP z = 7.72 (PRE) and 5.59 (OB), both p <0.001) (**Fig. 3E**, green). Notably, loci linked to differentiation-enhanced genes also showed substantial Dex-induced accessibility gains in precursor cells despite the absence of productive transcriptional activation (RAP z = 4.1 (pre) and 4.14 (OB), both p <0.001) (**Fig. 3E**, orange). Together, these findings indicate that Dex-induced chromatin opening occurs largely independently of transcriptional output.

Finally, we zoomed in on the proximal enhancers of *TSC22D3* and *MT1E*, two genes that displayed stronger Dex-induced expression in osteoblasts than in precursor cells and (**Fig. 2G**), at this level, also revealed largely comparable chromatin accessibility profiles between cell states (**Fig. 3F**). At the *TSC22D3* locus, four accessibility peaks were induced following Dex treatment in both precursor and osteoblast cells, with one peak already accessible under basal conditions. Similarly, at the *MT1E* locus, two prominent enhancers were already accessible in unstimulated cells, while Dex further increased accessibility across multiple nearby peaks (**Fig. 3F**, top). Using public ChIP-Atlas datasets, we next overlapped these regions with ChIP-seq occupancy data, which were represented as consensus factor occupancy tracks, where the height reflects the fraction of independent datasets reporting factor binding at a genomic position (**Fig. 3F**, bottom). Most inducible accessibility peaks coincided with binding sites for GR and multiple transcriptional co-regulators, including NCOA family members and EP300. Despite the substantially greater transcriptional induction of both genes in differentiated osteoblasts, their chromatin accessibility profiles and enhancer architecture were highly similar between cell states. Together, these findings suggest that additional differentiation-dependent regulatory mechanisms are required to convert GR chromatin engagement into productive transcriptional activation in osteoblasts.

### Activated GR engages a network of chromatin-remodeling and transcriptional regulatory complexes in differentiated osteoblasts

To weigh in the contribution of protein-protein interactions to the transcriptional regulation of GR in differentiated osteoblasts, which exhibited the highest transcriptional throughput, we resolved the endogenous GR interactor profile using rapid immunoprecipitation mass spectrometry of endogenous proteins (RIME). To capture GR-associated protein networks throughout the cell, formaldehyde-fixed whole-cell lysates were used from cells that were treated for 2h with Dex (100nM) or DMSO (**Fig. 4A**, **Fig.S5A**). Using a missingness-aware analytical framework (**Fig. S5B-G**), we identified 476 GR-interacting proteins across treatments (Dex and DMSO), whereby we observed that Dex substantially remodeled the GR interactome, with 60 proteins significantly enriched upon Dex treatment and yielding an additional 79 Dex-unique proteins (exclusively detected in the GR-IP:Dex condition), adding up to 139 Dex-enriched interactors (**Fig. 4B-C** and **Fig. S5F,G**). The Dex-unique protein subset showed low variability of protein abundance across replicates of one condition and was therefore considered bona fide condition-specific rather than stochastic detections (**Fig. S5G**).

**Figure 4.**
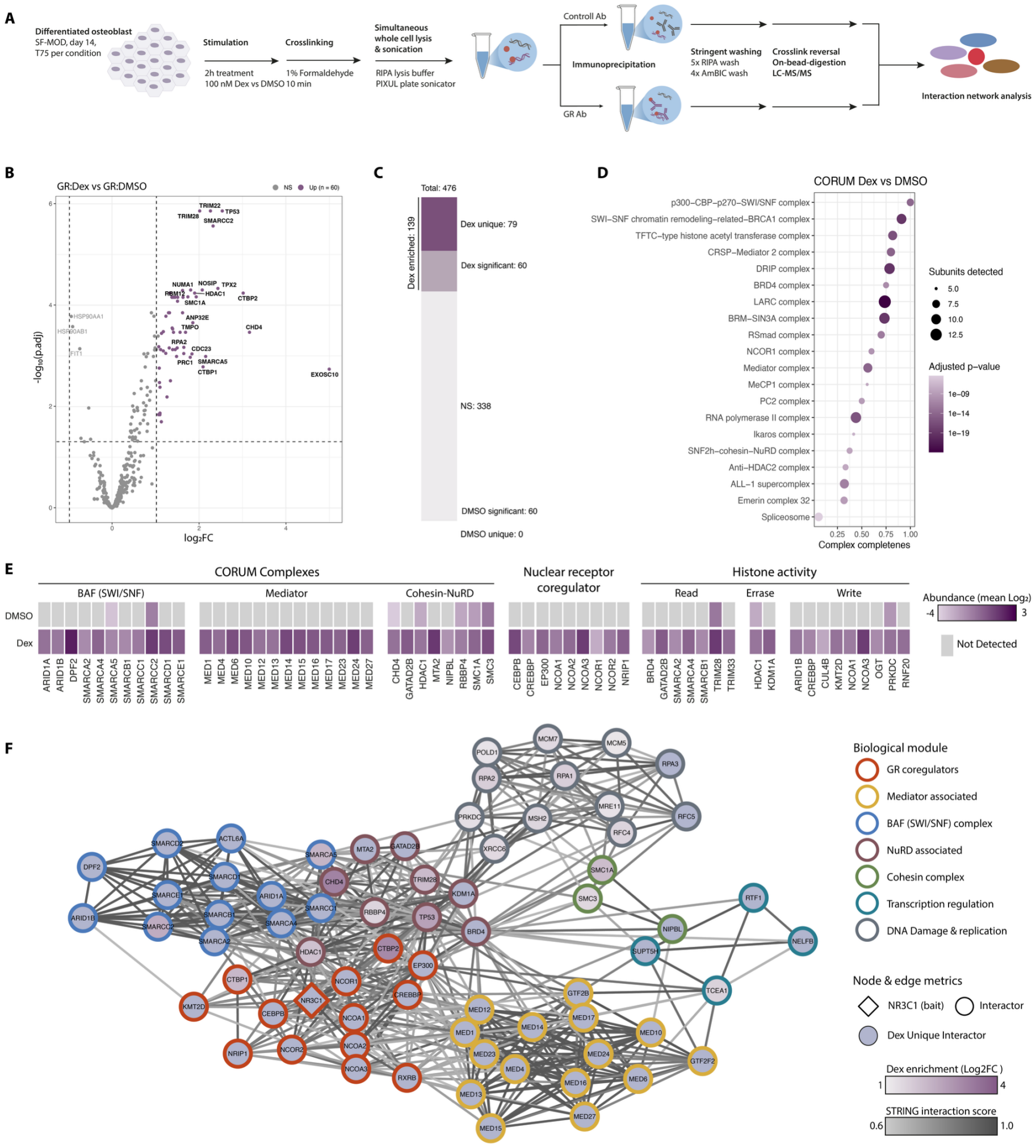
GR’s interactome is reorganized into distinct regulatory modules following Dex treatment of differentiated osteoblasts. (**A**) Graphical overview of whole-cell RIME in differentiated osteoblasts. (**B**) Volcano plot showing Dex-induced interactor recruitment in the GR IP conditions. (**C**) Enrichment bar chart showing the distribution of detected proteins into Dex/DMSO unique, Dex/DMSO significantly enriched, and not significantly (NS) enriched for GR:Dex vs GR:DMSO, with Dex-enriched proteins being the combination of Dex unique and Dex significantly enriched proteins. (**D**) Dot chart following complex enrichment analysis using EnrichR(CORUMdb) of the Dex-enriched interactome (p_adj_<0.05; n=4). (**E**) Abundance chart (mean Log_2_ abundance, n=4) divided into top CORUM complexes from D, nuclear receptor coregulator, and histone modifying enzymes (EpiGuide database). (**F**) Leiden clustering-based predicted interaction network of Dex-enriched proteins from D-E represented by nodes and filled by Dex-enrichment (Log2FC) with node-edge colors representing biological modules arising from Leiden clustering. Nodes are linked together with edges representing STRING interaction score by saturation gradient.

As expected, Dex treatment reduced interactions with the chaperones HSP90AA1 and HSP90AB1 while Dex-enriched interactors were predominantly nuclear proteins, including TP53 and multiple members of the SWI/SNF chromatin-remodeling complex (**Fig. 4B**). The loss of HSP90-associated interactions together with the increased association of GR with nuclear regulatory proteins is consistent with ligand-induced receptor activation, including release from the cytoplasmic chaperone complex, and engagement of a transcriptionally active nuclear interaction network, supporting the robustness of the whole-cell RIME approach.

To annotate GR-enriched protein complexes in an unbiased way, EnrichR analysis using the CORUM database led to 20 Dex-enriched complexes, with the SWI/SNF (BAF) chromatin remodeling complex as a predominant component of the GR interactome (**Fig. 4D**). In addition to the near-complete canonical BAF complex, proteins associated with several other functional complexes were enriched, including the DRIP, BRD4, Mediator, and Cohesin-NuRD complexes, highlighting a broad chromatin regulatory landscape associated with GR in differentiated osteoblasts treated with Dex. To further characterize the identified interactors, proteins were annotated using a manually curated GR coregulator protein set (*35*, *36*), and the EpiFactor database (*37*). This classification identified numerous enriched nuclear receptor coregulators as well as histone-associated proteins with reader (e.g. BRD4, SMARCB1, GATAD2B), writer (RNF20, PRKDC, KMT2D), and eraser (HDAC1 and KDM1A) activities (**Fig. 4E**). Established GR coregulators included the co-activators NCOA1, NCOA2, NCOA3, and EP300, together with the co-repressors NCOR1, NCOR2, and NRIP1.

Next, we complemented the CORUM-based analyses with Leiden clustering to segregate proteins into interaction clusters based on STRINGdb interaction scores (**Fig. 4F**). STRINGdb-guided Leiden clustering identified seven functional interaction modules. GR localized to a core regulatory cluster containing established GR coregulators (incl. NCOA1-3, CTBP1/2, EP300 and CREBBP) together with other transcription factors. Adjacent to this cluster was a NuRD-associated module containing MTA2, CHD4, RBBP4, GATAD2B, HDAC1 and KDM1A. The canonical BAF complex formed a distinct and highly interconnected cluster, whereas mediator-associated proteins clustered together with general transcription factors involved in transcription initiation, including GTF2B and GTF2F. Smaller clusters represented cohesin-mediated chromatin looping and DNA replication/repair processes.

Collectively, our RIME data support that the BAF complex represents a dominant interaction module of GR in differentiated osteoblasts. The concurrent enrichment of both activating and repressive chromatin regulators indicates that GR orchestrates a dynamic regulatory interactor network capable of promoting transcriptional activation or repression, consistent with the transcriptome responses observed upon Dex treatment.GR coregulator module expression is upregulated during osteoblast differentiation and enhances GR transcriptional throughput.

### GR coregulator module expression is upregulated during osteoblast differentiation and enhances GR transcriptional throughput

To link the osteoblast transcriptome (**Fig. 2A-G**) with the Dex-induced GR interactome identified by RIME (**Fig. 4A-F**), we integrated both datasets (**Fig. 5A**). This approach enables simultaneous assessment of both differentiation-dependent and Dex-dependent gene regulation of GR interactors. Of the 139 Dex-enriched GR interactors identified by RIME (**Fig. 4B-C**), a substantial proportion displayed altered gene expression during osteoblast differentiation (**Fig. 5B**). A subset thereof reached statistical significance as being regulated by differentiation alone (39 factors, p_adj_ < 0.05). Others were regulated by Dex (2 factors) or by differentiation and Dex (2 factors) or remained unchanged (95 factors; **Fig. S6A**). The differentiation-regulated factors showed no clear pattern or complex enrichment, as they contain proteins across the whole interactome. Together, our data indicate that osteoblast differentiation remodeled the expression landscape of the GR interactome.

**Figure 5.**
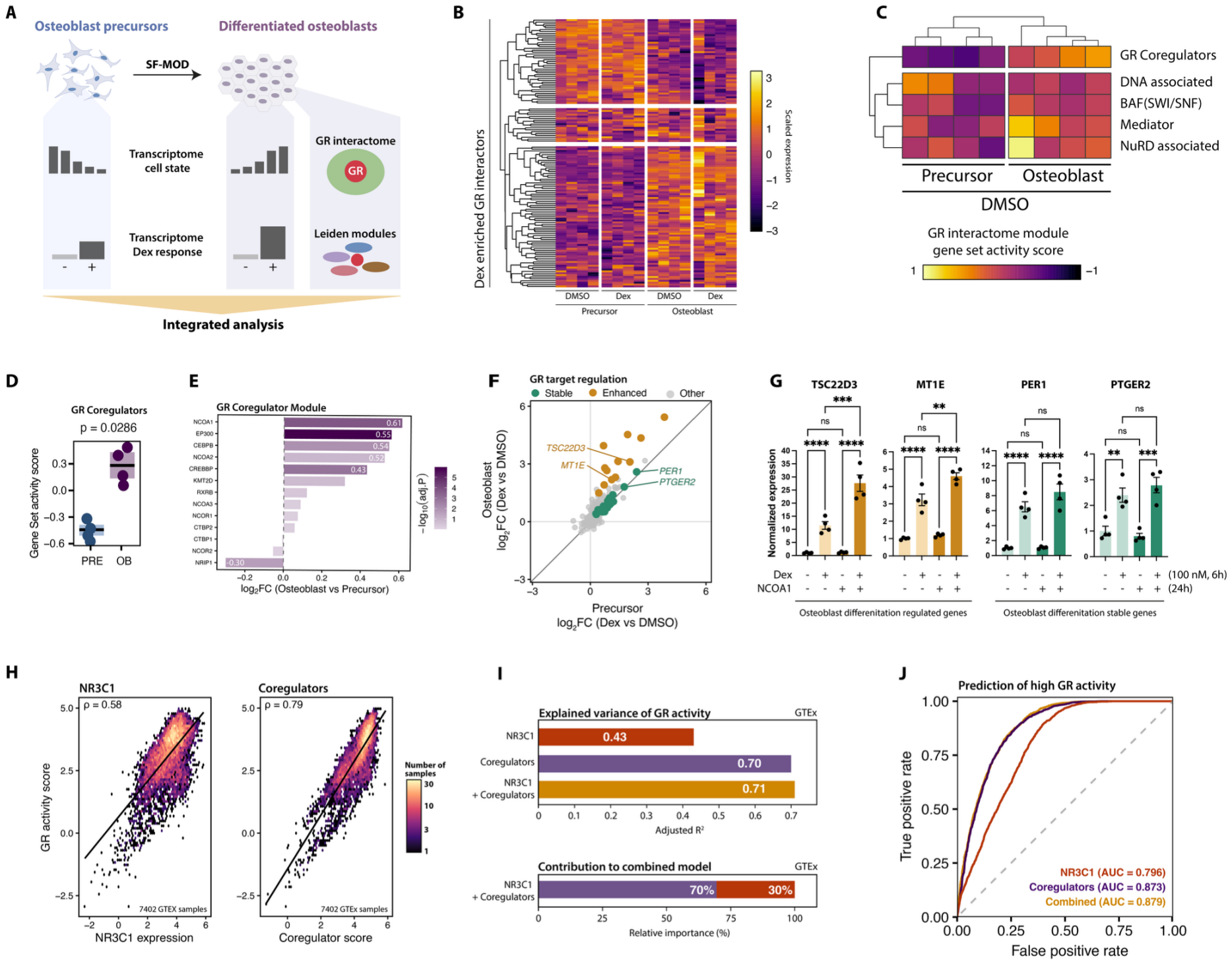
GR coregulator abundance predicts and selectively potentiates GR activity. (**A**) Graphical overview of the integrated multi-omics analysis. In a first phase, transcriptomics data on cell state and Dex response in precursors and differentiated osteoblasts are mapped on the Dex-enriched GR interactome (green). In a second phase, the modularized interactome (generated through Leiden clustering; see Fig. 4F) was used to determine enrichment of GR interaction modules. (**B**) Heatmap of gene expression levels of the Dex-enriched proteins (138 targets where detected on RNA-seq) across differentiation state and Dex treatment (n=4, precursor vs osteoblast; 100 nM Dex vs DMSO for 6h; p_adj_ < 0.05). (**C**) Heatmap showing gene set activity score (average expression of all genes in an interaction module per sample) for GR interactome modules (n=4, modules containing more than three targets, osteoblast vs precursor). (**D**) Pathway activity analysis of GR coregulator module (n=4, osteoblast vs precursor). (**E**) Bar chart showing Log_2_FC and adjusted p_adj_-values of genes within the GR coregulator module for osteoblast:DMSO vs precursor:DMSO (n=4). (**F**) Scatter plot showing GR activity signature genes induced by Dex treatment in precursor cells (x-axis) and osteoblast cells (y-axis) as Log_2_FC. Genes marked in green show stable induction in both cell states, while genes in yellow show enhanced induction in osteoblast cells. (Log_2_FC (Dex vs DMSO), p_adj_ < 0.01 for at least one cell state, n=4). (**G**) Barplots showing the normalized expression of target genes following NCOA1 overexpression in precursor osteoblasts and 100nM Dex or DMSO treatment for 6h. Results were analyzed in CFX Maestro software with YWHAZ, HPRT1, and PPIA as reference genes (n=4, data represented as mean +/- SEM, with each dot representing a biological replicate). (**H**) Scatter plots showing the correlation of per-sample expression of the GR activity signature score (y-axis, left and right plots) and expression of *NR3C1* (GR) (x-axis, left panel) or GR Coregulator Module expression (x-axis, right panel) across 7402 pan-tissue GTEx samples. (**I**) Bar plots showing adjusted R² values demonstrating the variance explained in GR activity signature scores by coregulator expression, *NR3C1* expression, or both (top), and the relative importance of each variable in the model including both *NR3C1* and coregulator expression as explanatory variables for GR activity (bottom). (**J**) Receiver operating characteristic (ROC) curve showing the prediction of samples with high GR activity signature scores (top 25% of samples based on GR activity signature) using *NR3C1* expression, GR coregulator module expression, or the combination of both variables as classifiers. RNAseq-data were analyzed in RStudio using DESEQ2 (B-F). Pathway activity score was tested using Wilcoxon rank-sum test (D). GTEx data was consulted via UCSX Xena. Statistical abbreviations: ns, not significant; * : p < 0.05, ** : p < 0.01, *** : p < 0.001, **** : p < 0.0001.

Using the Leiden-clustering-derived interaction module (**Fig. 4F**), we next performed pathway activity analysis to determine whether specific functional modules within the GR interactome were preferentially regulated during differentiation. Among all identified modules, only the GR coregulator module displayed a consistent, significant increase in activity across all osteoblast replicates in basal conditions (**Fig. 5C,D**). Inspection of individual GR coregulator module members revealed broad upregulation of multiple GR co-regulators, including NCOA1, EP300, and CEBPB in differentiated osteoblasts compared to precursors (**Fig. 5E**).

To clarify whether increased coregulator abundance contributes to enhanced GR transcriptional activity (**Fig. 2E-G**), precursor cells were transiently transfected with an NCOA1 expression construct (**Fig. S6B**, left). Considering both differentiation-enhanced genes and differentiation-stable genes (**Fig. 5F**), we then assessed if NCOA1 over expression could mimic the potentiating effect of osteoblast differentiation. NCOA1 overexpression markedly increased Dex-induced expression of *TSC22D3* and *MT1E* (**Fig. 5G** and **Fig. S6B**), recapitulating the potentiating effect observed in the differentiated osteoblasts. Strikingly, NCOA1 overexpression did not increase the Dex-induced expression of *PER1* and *PTGER2* (**Fig. 5G**), reflecting their stable Dex-induction profile in precursor and osteoblast cells. In contrast, GR-mediated repression of *MAP2K3* remained unaffected (**Fig. S6B**, right), consistent with the observation that osteoblast differentiation primarily enhances transcriptional activation programs rather than repression-driven programs. Collectively, these findings implicate increased GR coregulator expression during osteoblast differentiation as a mechanism underlying the enhanced transcriptional response to Dex.

### GR coregulator expression is a greater determinant of GR transcriptional activity then *NR3C1* expression

To broaden the scope of our findings, we investigated whether the relationship between coregulator abundance and GR activity extends beyond osteoblasts. To this end, we performed a pan-tissue analysis of the Genotype-Tissue Expression (GTEx) cohort, comprising more than 7 000 healthy human tissue samples. Consistent with previous reports (*26*), *NR3C1* expression positively correlated with GR activity scores (ρ*_NR3C1_* = 0.58) (**Fig. 5H**, left). However, expression of the GR coregulator module exhibited a substantially stronger correlation with GR activity scores (ρ_CoReg_ = 0.79) (**Fig. 5H**, right). Segregation of the GTEx dataset into quartiles showed that the GR activity score rises with increasing expression of *NR3C1* and the GR coregulator module over the quartiles, yet the range of the median GR activity score was nonetheless larger for the GR coregulator quartiles (2.09-4.06) compared to the *NR3C1* quartiles (2.33-3.97) (**Fig. S6C**). Besides the range of the median GR activity score, also the explained variance is larger for the GR coregulator module than *NR3C1* expression (R^2^_CoReg_ = 0.70 vs R^2^_*NR3C1*_ = 0.43). Interestingly, combining both coregulator expression and *NR3C1* expression had largely no effect on the explained variance (R^2^_CoReg + *NR3C1*_ = 0.71) (**Fig. 5I**, top).

To deeper understand the interplay between *NR3C1* expression and GR coregulator expression on the GR activity scores, a heatmap was drafted in which the GR activity was divided into 25 bins based on both *NR3C1* and GR coregulator expression quartiles. Using this heatmap, we revealed clear GR coregulator-driven patterns (**Fig. S6D**). Indeed, relative importance analysis further demonstrated that GR coregulator expression accounted for 70% of the explained variance in GR activity scores, compared to 30% for *NR3C1* expression (**Fig. 5I**, bottom). Consistent with this observation, GR coregulator expression predicted samples with high GR activity score (top 25%) more accurately (AUC_CoReg_ = 0.849) than *NR3C1* expression alone (AUC*_NR3C1_* = 0.758), while combining both variables provided no improvement (**Fig. 5J**). As GTEx encompasses multiple tissue types, Spearman correlations between GR activity scores and the expression of either GR coregulators or *NR3C1* were calculated separately for each tissue type with more than 30 samples (Fig. S6E). This analysis revealed consistently positive correlations between GR activity and coregulator expression (median ρ_CoReg_ = 0.7, range : 0.191 to 0.941), whereas correlations with NR3C1 expression were more variable (median ρ*_NR3C1_* = 0.272, range : -0.4 to 0.9). Together, these findings indicate that coregulator abundance is a major determinant of GR transcriptional activity in healthy human tissues, likely to a higher extent than receptor expression.

## Discussion

In this study, we have developed a steroid-free osteoblast differentiation protocol that enabled us to study human osteoblast-specific GC signaling (**Fig. 6)**. We demonstrated that culturing human hFOB1.19 cells in the absence of GCs supports osteoblast maturation and mineralization by day 14 and is accompanied by a rearrangement in osteoblast signaling pathways in line with maturation. Dex supplementation instead prevented mineralization. Using transcriptomic analysis, we revealed that GR-mediated gene activation is enhanced in differentiated osteoblasts compared to precursor cells, corroborated by an increased fold-induction of GR Ser211 phosphorylation. This enhanced transcriptional output of GR did not stem from increased Dex-induced chromatin accessibility, which remained unchanged across cell states, but was shaped by quantitative coregulator differences. Indeed, integration of transcriptomics and interactomics datasets identified a GR coregulator module whose expression was increased during osteoblast differentiation and is responsible for the enhanced GR transcriptional throughput. Finally, using public datasets we corroborated that coregulator expression is likely a more important determinant of GR transcriptional activity than the *NR3C1* expression levels, a finding of which the importance may stretch beyond this cell context and study.

**Figure 6.**
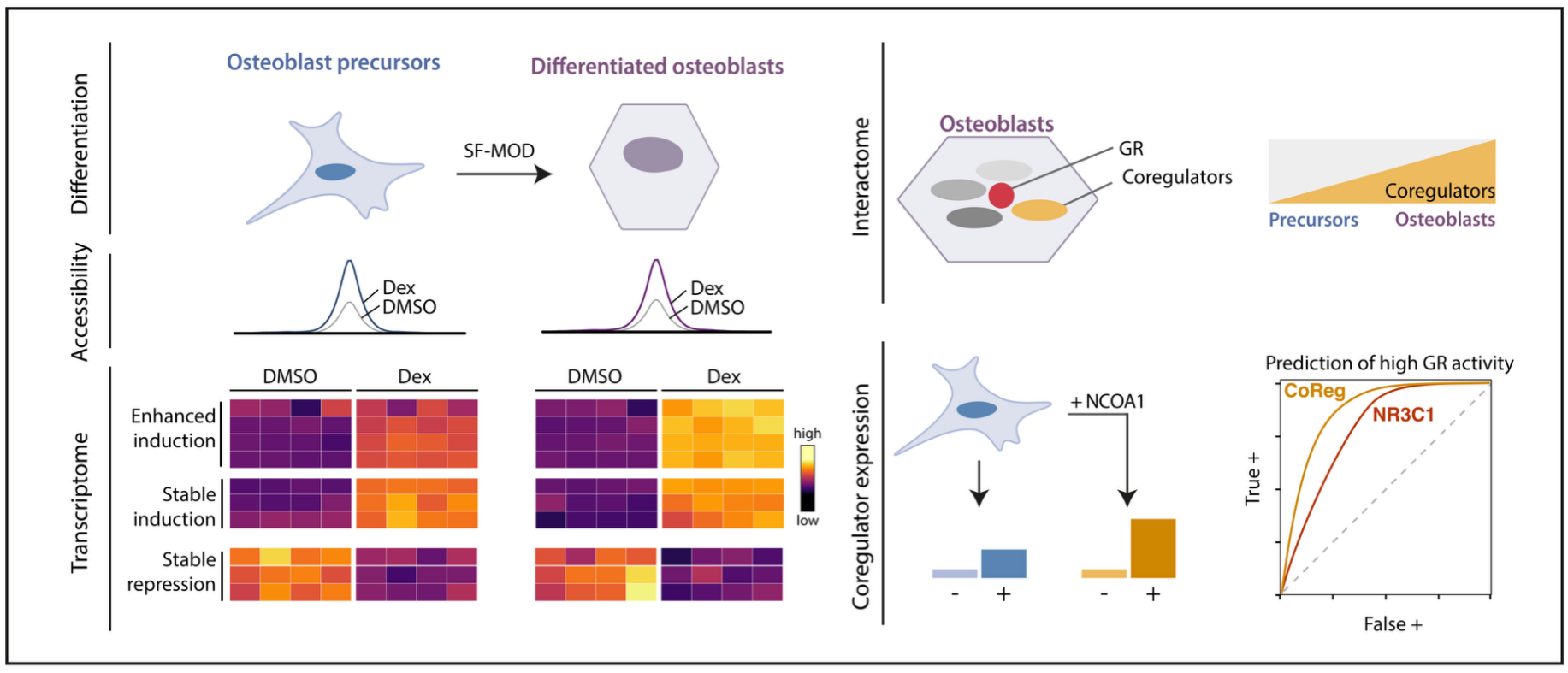
Osteoblast differentiation reshapes GR transcriptional activity through increased coregulator expression. Osteoblast differentiation does not alter GC-induced chromatin accessibility but does increase GR-mediated transcriptomic responses. The GR coregulator module, identified by interactomics in osteoblasts, gained expression during osteoblast differentiation. Overexpression of NCOA1 in precursor osteoblasts enhanced GR-mediated induction similarly as in differentiated osteoblasts. Lastly, expression of the GR coregulator module is more predictive for high GR activity than *NR3C1* expression.

Our findings shed light on the conundrum of GC supplementation during osteoblast differentiation and the role of GR being essential and detrimental for bone development, as chronic supplementation of Dex info the SF-MOD cocktail inhibited mineralization. *In cellulo* studies on primary mouse osteoblasts show that GR knockdown reduces differentiation in a model where Dex treatment also inhibits mineralization (*38*). Moreover, studies with immortalized human bone mesenchymal stem cells highlight a GC-dosage effect by showing that the Dex dose changes the behavior of GR activation going from pro-osteogenic at a low dose to pro-adipogenic at a higher dose (*39*). The effect of GC dose was also studied *in vivo*, where detrimental effects of elevated GC levels were also recapitulated by tuning the local concentration of endogenous cortisol (*40*). Finally, *in vivo* studies with osteoblast-specific GR knockouts show impaired bone formation, while GR overactivation with synthetic ligands results in GC-induced osteoporosis (*9*, *17*, *19*, *41–44*). Altogether, these studies highlight the dual role of GR activation in osteoblasts and show that our model at least partially recapitulates features of GC-induced osteoporosis, which establishes its relevance.

During the differentiation of the hFOB1.19 model, marked changes in osteoblast pathway activities occur. Literature supports that osteoblast differentiation involves the transition of stem cells to precursor osteoblasts and maturation to differentiated osteoblasts, and is controlled by regulatory proteins, cell-cell contacts, and exogenous factors (*19*). We examined key hallmarks of this process by using a panel of marker genes and investigating the regulation of gene sets. For instance, differentiation is accompanied by slower-dividing cells and results in the downregulation of *G2M signaling* (*45*), which we observed in our study. Several pathways are also upregulated during osteoblast differentiation when starting from stem cells, including *osteoblast differentiation*, *bone mineralization*, and *bone remodeling*. Interestingly, in our model *osteoblast differentiation* is downregulated, *bone mineralization* is stable, and *bone remodeling* is upregulated at day 14. Because hFOB1.19 cells were also found to harbor features of mature osteoblasts at this time point, including matrix mineralization and increased expression of osteocalcin (*BGLAP*) and bone sialoprotein (*IBSP*), the regulation of the above gene sets suggest that differentiation is (nearly) complete at day 14. Additionally, *Inflammatory signaling* is upregulated in concordance with previous work (*46*), and supports bone mineralization and fracture repair. Altogether, these pathway analyses support the acquisition of a mature osteoblast phenotype by day 14, establishing hFOB1.19 cells as a relevant model for subsequent mechanistic investigations.

Our transcriptomic analyses identified osteoblast differentiation state as a major determinant of GR signaling output. While GR target genes, including *MT1E* and *TSC22D3*, were induced by Dex in precursor cells, differentiated cells exhibited a substantially stronger transcriptional response to Dex, resulting in markedly enhanced gene expression. These findings were corroborated by the well-established GR activity signature (*26*), a hallmark of GR-mediated gene activation, which was increased in the differentiated osteoblasts. Notably, this pattern was recapitulated in publicly available single-cell transcriptomic datasets. Our *in silico* analysis revealed that the GR activity signature scores varied across osteoblast-lineage differentiation stages, increasing from precursor to mature osteoblast populations before declining in terminal osteoblasts. Expression of *TSC22D3* and *MT1E* followed a similar trend, providing independent support for the enhanced GR activity observed in differentiated hFOB1.19 osteoblasts and in extension once more support the relevance of our hFOB1.19 model. We further confirmed the enhanced GR transcriptional activity at the protein level by showing that the Dex-induced phosphorylation of GR at serine 211 showed a greater fold-induction in differentiated osteoblasts. In line herewith, literature supports this modification’s association with increased GR transcriptional activity and enhanced induction of target genes including *TSC22D3* (*27*). Interestingly, although osteoblast differentiation markedly enhanced GR-mediated gene activation, repression of genes such as IL11, LIF, MAP2K3, and OPG remained relatively stable between cell states.

Together, our transcriptomics data suggest that the mechanisms driving enhanced GR activity during osteoblast differentiation preferentially potentiate transcriptional activation rather than transcriptional repression.

Our genome-wide ATAC-seq further revealed that chromatin accessibility does not underlie the enhanced GR activity in differentiated osteoblasts. However, Dex did broadly increase chromatin accessibility, which is consistent with previous reports (*31–34*), and in a similar manner in both cell states. Interestingly, while Dex increased the accessibility in the vicinity of several GR-responsive loci in both cell states, this was completely uncoupled from whether the expression of a gene was only induced significantly in osteoblasts (*ZBTB16*), enhanced (*TSC22D3*, *MT1E*) or stayed stable (*PER1*) upon Dex treatment following differentiation. Furthermore, the enhancer architecture and accessibility profiles in distal enhancers of *TSC22D3* and *MT1E* were highly similar between precursor and differentiated osteoblasts, even though their expression was enhanced by Dex during differentiation. In addition, Dex-downregulated peaks showed enrichment of AP-1 family motifs, indicating that AP-1-associated chromatin remodeling occurs in a broadly similar manner in precursor and differentiated osteoblasts. Consistently, AP-1-driven target genes, such as IL11 (*25*), exhibited similar downregulation in both cell states. Together, these findings suggest that transcriptional output and chromatin accessibility are not per se coupled.

Using whole-cell RIME, we resolved the interactome of GR in osteoblasts and identified 139 GR-interacting proteins following Dex treatment in differentiated osteoblasts. Leiden-based clustering revealed functional interaction modules, including the well-established BAF, NuRD and mediator complexes, along with a GR coregulator module that contained among others EP300 and NCOA1 (*35*, *36*). Integrating the GR interactome with the transcriptome highlighted the GR coregulator module as a potential determinant of enhanced GR activity. Integrating the GR interactome with the transcriptome identified the GR coregulator module as a potential determinant of enhanced GR activity, as it was the only functional interaction module whose expression increased upon osteoblast differentiation.

In support, NCOA1 overexpression in precursor cells enhanced Dex-induced expression of *TSC22D3* and *MT1E*, mimicking the increased GR responsiveness observed in differentiated osteoblasts. Notably, this effect was gene target-specific, as Dex induction of *PER1* remained unchanged, mirroring its stable responsiveness during osteoblast differentiation. Although overexpression of one member of the GR coregulator module (NCOA1) was sufficient to potentiate GR transcriptional activity (*33*, *47*, *48*), we reason that at the endogenous level it is likely that several members of the coregulator module are responsible for jointly boosting GR-mediated gene activation in differentiated osteoblasts. In agreement with this mechanism, increased expression of the GR coregulator module does align with the highly similar enhancer architectures that we found between both cell states. Consistent with this, the dosage of coregulators does not necessarily change the binding patterns of characteristics of GR, but it does impact the functional consequences of GR binding, as such an increased dosage of coregulators can improve GR’s ability to engage multi-protein complexes at these enhancers (*49*). In support of this proposed mechanism, analysis of the Genotype-Tissue Expression (GTEx) database further revealed that endogenous coregulator expression is strongly associated with GR transcriptional activity across 7,402 healthy human tissue samples, outperforming GR expression itself in predicting heightened GR activity. Importantly, this association was consistently observed across individual tissue types, supporting a broader role for coregulator abundance in shaping GR transcriptional output. Together, these data support a model in which differentiation state governs GR transcriptional output not by directly reorganizing the chromatin accessibility but via cell state-specific increases in coregulator abundance.

The hFOB1.19 osteoblast model provides a unique human cell system allowing osteoblast differentiation without GC supplementation. Still, its partially immortalized nature may not fully recapitulate primary osteoblast biology. At present, no alternative established human osteoblast model supports GC-free differentiation, precluding independent validation. Nevertheless, the differentiation-associated increase in GR activity observed in hFOB1.19 cells was independently supported by analyses of public single-cell transcriptomic datasets from human bone specimens, supporting the biological relevance of our findings.

In conclusion, we established via SF-MOD-mediated differentiation that a mature human osteoblast state emerges that is transcriptionally and functionally distinct from its precursors. We revealed that GR-mediated gene activation is enhanced in differentiated osteoblasts and shaped by differences in poised GR coregulator abundance. The potentiating effect of endogenous coregulator expression on gene transcription likely extends beyond this study and cell model, as coregulator expression was found to be predictive for GR activity across tissues. Our findings imply that coregulator-dependent amplification determines the magnitude of the GC response in mature osteoblasts and potentially other cell types, hereby driving cell state-specific GR signaling. Ultimately, exploiting coregulator availability could impact the behavior of the GR towards enhanced therapeutic benefit.

## Methods

### Cell culture

hFOB1.19 human fetal osteoblasts (ATCC CRL-3602) were cultured at 37°C in humidified incubators with 5% CO_2_. Cells were maintained in growth media consisting of Dulbecco’s Modified Eagle Medium / Nutrient Mixture F12 (DMEM/F12, Gibco) supplemented with 10% fetal bovine serum (FBS, Gibco) and 0.3 µg/mL G418 (Gibco). Cell cultures were routinely confirmed to be mycoplasma-negative (MycoAlert kit, Lonza). To study precursor osteoblasts, hFOB1.19 were seeded at subconfluent density in DMEM/F12 supplemented with 10% charcoal-treated serum (CTS, Gibco) and 0.3 µg/mL G418. Following a 48 h adaptation period, cells were treated as indicated. Total solvent concentrations were kept equal across all compared experimental conditions. Dexamethasone (Dex, Sigma-Aldrich) was dissolved in DMSO to prepare a 10 mM stock solution and stored at -20°C protected from light.

### Human osteoblast differentiation

The steroid-free minimal differentiation medium (SF-MOD) consisted of DMEM/F12 supplemented with 5% CTS, 0.3 µg/mL G418, 10 mM ß-glycerophosphate (ßGP, Sigma-Aldrich), and 300 µM L-ascorbic acid (AA, Sigma-Aldrich). ßGP and AA stock solutions, respectively, 1 M and 60 mM, were prepared in PBS (Gibco), sterile-filtered, and stored at -20°C protected from light until use. To study osteogenic differentiation, hFOB1.19 cells were seeded in growth medium (day -3). After 72 h, the medium was replaced with SF-MOD (day 0). Differentiation medium was refreshed every 2-3 days until day 14 unless otherwise stated.

### Alizarin Red S staining

Alizarin Red S (ARS) powder (Sigma-Aldrich) was dissolved in double-distilled water at a final concentration of 40 mM. The pH was initially adjusted to 2.0 using 1% HCl, and the solution was stirred overnight protected from light. Subsequently, the pH was adjusted to 4.2 using 10% NH₄OH. The staining solution was clarified by centrifugation for 10 min at 6000 rpm, after which the supernatant was decanted and stored at 4°C protected from light for up to 2 months. Before use, the solution was sterile-filtered to prevent precipitate formation during staining.

Cell monolayers were washed with phosphate-buffered saline (PBS) and fixed in 4% paraformaldehyde for 20 min at room temperature. Following fixation, cells were washed twice with PBS and stored at 4°C in PBS supplemented with 1% penicillin/streptomycin until further processing. For staining, 200 μL ARS solution was added per well of a 48-well plate and incubated for 15 min. Subsequently, monolayers were washed eight times with Milli-Q water (pH corrected with Acetic acid or amonium chloride to pH5), consisting of three 5-min washes followed by five 10-min washes. Finally, cells were rinsed with PBS supplemented with 1% penicillin/streptomycin followed by drying at RT and storage at 4°C.

Images were acquired using a Leica DMi8 microscope and processed in Fiji using identical white balance and brightness settings across all conditions equally. ARS staining was quantified by semi-quantitative dye elution using a solution containing 10% acetic acid, 20% methanol, and 70% Milli-Q water, with incubation overnight at room temperature protected from light. The eluted dye was subsequently quantified using a Varioskan microplate reader by measuring absorbance at 420 nm.

### Reverse transcription quantitative polymerase chain reaction (RT-qPCR)

Total RNA was isolated using Maxwell® simplyRNA Cells and Tissue kit (Promega), after which 1000 ng of RNA was reverse transcribed (RT) into cDNA using the iScript cDNA synthesis kit (Bio-Rad). Hereafter, quantitative PCR (qPCR) was performed in a CFX-Opus384 system (BioRad) using SYBR Green I Master mix (Roche Diagnostics) for 45 amplification cycles. Primer sequences are available in Supplementary Table S1. RT-qPCR was analysed using CFX-Maestro software (Bio-Rad) using *PPIA*, *HPRT1*, and *YWHAZ* as reference genes.

### Cell viability assay

Precursor osteoblasts were seeded at subconfluent density in 96-well plates and allowed to adhere for 24 h. Differentiated osteoblasts were differentiated as described in T75 flasks until day 11, harvested by trypsinization, and reseeded at confluent density in 96-well plates in SF-MOD medium for 24 h. Both precursor cells as differentiating osteoblasts were then treated with dexamethasone (Dex; 10⁻⁵–10⁻¹⁰ M) or vehicle (DMSO) for 72 h in DMEM/F-12 supplemented with 10% CTS (Gibco) and 0.3 ug/mL G418 (Gibco) (for precursor osteoblasts) or SF-MOD medium (differentiated osteoblasts). Cell viability was assessed using the CellTiter-Glo® Luminescent Cell Viability Assay (Promega). Briefly, culture medium was replaced with 50 μL PBS and 50 μL CellTiter-Glo® reagent was added. Plates were shaken for 2 min, incubated for 10 min at room temperature, and luminescence was measured using an EnVision plate reader (PerkinElmer). Three technical replicates were averaged to obtain one biological replicate, and values were normalized to untreated controls.

### Bulk RNA Barcoding sequencing

Total RNA was isolated using Maxwell® simplyRNA Cells and Tissue kit (Promega). BRB-seq libraries were prepared using the BRB-seq kit (Alithea Genomics), according to the manufacturer’s instructions. Libraries were sequenced on a DNBSEQ platform (MGI) using paired-end sequencing (150 bp). Sequencing data were processed using our in-house https://github.com/Prekovic-Lab/BRB-seq_Snakemake_pipeline. Briefly, reads were demultiplexed and aligned to the reference genome using STARsolo, followed by unique molecular identifier (UMI)-based deduplication and gene-level quantification. The complete workflow, including software versions and processing parameters, is available in the linked GitHub repository.

Genes were prefiltered based on expression of at least 10 counts for all 4 samples for at least one condition. Differential gene expression analysis was performed using the DESeq2 package (version 1.46.0) in RStudio (version 4.4.2), using an interaction model. Gene sets where retreaved from MySigDB, GR Activity Signature from (*26*); an overview of used gene sets together with their identifiers can be found in the Supplementary Table. S2. Pathway activity analysis was performed by filtering on genes in the set, followed by Z scaling per gene. Afterward, the average is calculated per biological condition represented in heatmaps, followed by Wilcox testing between two experimental conditions for one gene set. In the case of the Dex effect on the GR activity signature, after Z scaling, the score for Dex conditions is subtracted from the DMSO conditions. Heatmaps were generated using the package pheatmap (version 1.0.1). Gene set enrichment analysis (GSEA) was performed using the fgsea package (1.32) on DESeq2(Res:stat) ranked genes.

### Cell lysis and western blotting (WB)

Precursor osteoblasts and differentiated osteoblasts were washed with PBS and collected in PBS supplemented with 2 mM EDTA. Cell pellets were obtained by centrifugation (500 × g, 5 min, 4°C) and lysed in TOTEX buffer (350 mM NaCl, 0.5 mM EDTA, 0.1 mM EGTA, 1 mM MgCl₂, 20 mM HEPES pH 7.9, 1% NP-40, and 20% glycerol) supplemented with Halt™ Protease and Phosphatase Inhibitor Cocktail (Thermo Fisher Scientific). Following 15 min incubation on ice, lysates were cleared by centrifugation (20,000 × g, 15 min, 4°C). Protein concentrations were determined using the DC Protein Assay (Bio-Rad). Equal amounts of protein (10 µg unless otherwise specified) were separated by SDS-PAGE using 8% or 15% polyacrylamide gels and transferred to nitrocellulose membranes (Cytiva). Membranes were blocked with StartBlock™ Blocking Buffer (Thermo Fisher Scientific) and incubated with the indicated primary antibodies (Supplementary Table S3) and species-specific secondary HRP-conjugated antibodies (Amersham ECL cat. nos. NA931, NA934, GE Healthcare). Protein bands were visualized using ECL Prime Western Blotting Detection Reagent (GE Healthcare) on an Amersham 680 imaging system (GE Healthcare). Band intensities were quantified using Fiji software.

### Analysis of public single-cell RNA sequencing data (scRNAseq)

We downloaded public BMMSC (GSE147287) and osteoblast (GSE147390) single-cell RNA-seq data from GEO and analyzed them in Seurat (v5.4.0). Cells where retained with 500–7,000 detected genes, fewer than 40,000 UMIs and less than 15% mitochondrial reads. Each dataset was log-normalized, and we used the 2,000 most variable genes for scaling and PCA, followed by anchor-based integration. On the integrated data, we clustered cells with the Louvain algorithm (12 PCs, resolution 0.2) and visualized them by UMAP, choosing the resolution with clustree. We removed contaminating clusters, identified by erythroid (HBA1, HBB), smooth-muscle (ACTA2, MYH11) and immune (PTPRC, S100A8/9, FCN1) markers. The remaining osteo-lineage cells were re-clustered (10 PCs, resolution 0.1). Using FindAllMarkers (Wilcoxon test) and canonical genes, we annotated the clusters as cycling BMMSCs and precursor, mature and terminal osteoblasts. Per cell, we computed a GR activity score as the mean log-normalised expression of a *GR activity signature* (*26*). We compared scores and single genes between populations with the Kruskal–Wallis test followed by Dunn’s test (Benjamini–Hochberg correction).

### Assay for Transposase Accesible Chromatin sequencing (ATACseq)

hFOB1.19 cells where differentiated using the described SF-MOD method until day 14, in paralel hFOB1.19 cells where cultured subconfluently in steroid free media. Cells where induced for 2 h with 100 nM Dex, cells where harvested with trypsin and passed trough a cellstrainer (gibco). ATAC-seq libraries were prepared using the ATAC-Seq Kit (Active Motif), according to the manufacturer’s instructions. Libraries were sequenced on a DNBSEQ platform (MGI) using paired-end sequencing (150 bp). Sequencing data were processed using our in-house https://github.com/Prekovic-Lab/ATAC-seq_Snakemake_pipeline. Briefly, reads were trimmed using Trim Galore and aligned to the reference genome using Bowtie2 with the very-sensitive preset. Reads with a mapping quality below 30, mitochondrial reads and reads overlapping blacklisted regions were excluded. Following correction for the Tn5 insertion offset, regions of accessible chromatin were identified using MACS3 (q < 0.01). The complete workflow, including software versions and processing parameters, is available in the linked GitHub repository. Owing to differences in signal-to-noise ratios between precursor and osteoblast samples, analyses were performed separately for each cell state, and chromatin accessibility was not quantitatively compared between cell states. For motif enrichment, we called a peak Dex-gained or Dex-lost at a fold change above 1.5 and compared it with unchanged peaks using JASPAR2022 CORE vertebrate motifs (*30*) (universalmotif, v1.42.2, p < 10⁻⁴, and monaLisa, v1.12.0) and Fisher’s exact test (BH-corrected). Differential accessibility was tested using limma (v3.62.2) (one coefficient per group, Dex vs DMSO per cell state) (eBayes with trend and robust moderation; Benjamini–Hochberg FDR < 0.05). We linked peaks to their nearest gene within 100 kb with ChIPseeker (hg38, v1.42.1). For each gene, we combined the signed peak z-scores with Stouffer’s method. We tested the full GR Activity Signature, and constructed genesets using the RNA-seq data; we started from the GR activity signature genes, we defined GR-regulated genes as those induced by Dex only in osteoblasts (OB padj < 0.05 and log2FC > 0.5; PRE padj > 0.05), and GR-stable-up genes as those induced in both cell states (log2FC > 0.5 in PRE and in OB) with no difference in Dex response between them (interaction |log2FC| < 0.25 and padj > 0.1). We compared RAP_obs with a null distribution from N = 1,000 random gene sets, matched on set size and on the number of linked peaks per gene (quintile bins). We report a z-score, z = (RAP_obs − μ_null) / σ_null, and a two-sided empirical p-value, p = (1 + #{i : |RAP_null,i − μ_null| ≥ |RAP_obs − μ_null|}) / (N + 1).

For the locus tracks, we averaged replicates of ATACseq (data from this publication), smoothed the signal and plotted it alongside publically available ChIP-Atlas (*50*) peaks for NR3C1, NCOA1–3, EP300, CREBBP, ARID1A and SMARCA4. For each factor, we took the ChIP-Atlas peak file (bed.gz) and counted, at each base of the region, how many peaks from all available ChIP-seq experiments overlapped it; we then smoothed this per-base count with a 21-bp rolling mean, so the track height shows how often that position was bound across experiments, scaled between 0-1.

### Rapid Immunoprecipitation Mass Spectrometry of Endogenous proteins (RIME)

hFOB1.19 where differentiated in T75’s using the SF-MOD method until day 14. Osteoblasts where stimulated with 100 nM Dex or equivalent DMSO for 2h. Media was replaced with DMEM/F12 and cells where fixed with 1% methanol free formaldehyde (Thermo Scientific) for 10’ whereafter the reaction was quenched with 0.125 M glycine (Duchefa Biochemie). Cells where washed twice with DPBS (Gibo), scraped and transferred to 1.5 mL tubes. Cell pellets where lysed in fresh RIPA (50 mM HEPES pH 7.6, 0.5 M LiCl, 1 mM EDTA pH 8.0, 1% NP-40, 0.7% Na-Deoxycholate) with protease inhibitor (Roche) for 15’ on ice whereafter lysates where sonicated using Pixul plate sonicator (Active Motif) for XX XX 10’. Lysate was cleared by adding 1% TritonX-100 and centrifuging 20 000 g 4°C for 15’. Protein concentration was determined as before.

Protein A dynabeads (Thermo Scientific) (25 uL per reaction) where washed with PBS with 0.5% BSA whereafter antibodies (GR vs Flag, 6 ug per reaction) where coupled overnight rotating at 4°C. 500 ug of lysate material in 500 uL reactions where added to the beads, whereafter they where rotated overnight at 4°C. Precipitated complex was washed five times in RIPA supplemented with protease inhibitor cocktail (Roche) and 4 times with 100 mM Ammonium bicarbonate. Each wash removed all liquid and replaced it with 500 uL whereafter being rotated for 5’ at 4°C. Hereafter beads where resuspended in 150 uL Trypsin digestion buffer (20 mM Tris-HCl pH 8, 2 mM CaCl_2_), whereafter 1 ug of mass spec grade trypsin (Promega) that was resuspended in trypsin dilution buffer was added to the resuspended beads. To reach 0.2 ug/uL trypsin. On bead digestion was performed for 4h at 37°C and 1200 rpm. Whereafter digested samples where removed from the beads and transferred to a new epp, reverse crosslinking was performed by incubating at 95°C for 5’. Hereafter trypsinization was completed by adding 1 ug of trypsin per reaction and incubating 37 °C 750 rpm overnight.

Samples where acidified by adding TFA to 1% and reduced by adding TCEP 2 mM. Peptides where purified using OMIX tips. Firstly tips where activated (80% acetonitrile, 0,1% TFA), whereafter tips where washed (0,1% TFA). Peptides where captured on the tips, washed (0,1% TFA), and eluted (60% acetonitrile, 0,1% TFA). Sample was collected in mass spec vials and dried via vacuum centrifugation and stored at -20 °C.

Samples where resuspended in loading solvent (0.1% trifluoroacetic acid in water/acetonitrile (ACN) (98:2, v/v)), whereafter 8 uL was injected. Orbitrap exploris 240 (Thermo Scientific) 1h per samples in DIA mode. Spectra where analyzed using DIA-NN 2.3.0 for each IP separately with match between runs. Peptides where predicted with a FDR cutoff of 0.01.

Data was imported in Rstudio version 4.4.2 according to community guidelines for DIA-NN 2.3.0, in short data was filtered out based on Lib.PG.Q.Value <= 0.01, Lib.Q.Value <= 0.01, Q.Value <= 0.01. Duplicates where removed, and peptides where only kept if they where deteted in 3 samples of either GR-IP or Flag-IP. Hereafter peptides where aggregated to protein groups, peptides where removed if they where not proteotypic and only protein groups where kept if they contained at least 2 peptides. Proteins in the CrapOme, where regarded as contaminants and removed. Samples where log transformed and normalized to the mean. Hereafter precursors where summarized to proteins using robust aggregate features(robustSummary). Statistical testing was performed using hypothesis test without imputation. Proteins enriched with a Log2FC > 2 and adj.pvallue > 0.05 where termed enriched for GR-IP. Proteins that where detected in GR samples and no Flag samples where termed GR-IP unique.

GR-IP enriched, and unique proteins where aggregated. And a new statistical test was performed using the GR-IP samples filtered on the GR interacting proteins for Dex versus DMSO. Proteins enriched with a Log2FC > 1 and adj.pvallue > 0.05 where termed Dex enriched, whilst proteins detected in all 4 GR-Dex samples and no GR-DMSO samples where termed Dex unique. Complex enrichment analysis was performed using EnrichR:CORUM, network analysis was performed using StringDB (*51*) interaction scores and Leiden clustering, networks where create using ggraph. Epigenetic factors where annotated using the EpiFactor database (*37*) whilst factors with DNA binding, and transcription factor activity where curated using the GEO database and termed transcription factors.

### Transient over expression

hFOB1.19 precursor cells were seeded in DMEM/F12 supplemented with 10% FBS and cultured overnight. Cells were transfected with pcDNA3.1(NCOA1-Flag) or control pcDNA3.1(LacZ-Flag) using FuGENE (Promega). NCOA1 plasmid was kindly provided by Dr. Erik Kalkhoven. Plasmid DNA was diluted in Opti-MEM (Gibco) and mixed with FuGENE at a 1:4 DNA-to-reagent ratio, following the manufacturer’s instructions. After 6h media was replaced with in DMEM/F12 supplemented with 10% CTS, 24h after transfection, cells where treated with 100 nM Dex or DMSO for 6h.

### Pan-tissue GR activity analysis

We downloaded RNA-seq expression data (RSEM, log2(TPM + 0.001)) for the GTEx cohort from UCSC Xena (TcgaTargetGtex_rsem_gene_tpm) with UCSCXenaTools. We mapped Ensembl IDs to gene symbols with org.Hs.eg.db. For each sample, we computed a GR activity score as the mean expression of the GR activity signature genes [ref]. We computed a GR interactome score as the mean expression of the coregulators identified by RIME. We excluded samples at the expression floor (score ≤ −9). We tested associations with Spearman correlation and with partial Spearman correlation adjusting for NR3C1 (ppcor). We fitted linear models of GR activity on NR3C1, on the interactome score and on both, and compared them by adjusted R² and a nested F-test. We estimated each predictor’s relative contribution with the LMG method (relaimpo). Finally, we used logistic regression to predict the quartile of samples with the highest GR activity from each predictor, and compared models by ROC AUC (pROC).

### Statistical analyses

Statistical analyses were performed using GraphPad Prism 10 or Rstudio, as specified in the figure legends. Sample size calculations were not performed upfront. Experiments were performed in at least three independent repetitions. Error bars represent the standard error of the mean (SEM). When the means of 2 groups were compared, a two-tailed independent Student’s t-test was used; when the means of more than 2 groups were compared, a one-way or two-way ANOVA with (Tukey’s or Sidak’s) multiple comparisons post-test was used, as detailed in the figure legends. Normal distribution and equality of variances were assumed. When P < 0.05, results were designated significant: *P < 0.05, **P < 0.01, ***P < 0.001, ****P < 0.0001, ns = non-significant.

## Data availability

Datasets will be available upon publication. Raw sequencing data used in this study are available in the following databases: RNA-seq data in the Gene Expression Omnibus (GEO) database with accession number GSExxxxxx. Mass spectrometry proteomics data have been deposited to the ProteomeXchange Consortium via the Proteomics Identification (PRIDE) partner repository with the dataset identifier PXDxxxxxx.

## Acknowledgements

We gratefully acknowledge the members of the Prekovic lab for their technical support, including BRB-seq library preparation and bioinformatic processing of sequencing data. We thank Annick Verhee for assistance with tissue culture and molecular biology. We thank the VIB Proteomics Core (VIB-UGent Center for Medical Biotechnology, Ghent, Belgium) for mass spectrometry analysis and the VIB Bioimaging Core Ghent (VIB-UGent Center for Inflammation Research), particularly Amanda Gonçalves, for support with brightfield imaging.

## Author information

Conceptualization: L.M., S.P., D.C., and K.D.B.; Methodology: L.M., M.H., and D.C.; Investigation: L.M. and C.V.B.; Formal analysis: L.M., M.H., and S.P.; Data curation: L.M.; Visualization: L.M. and D.C.; Writing – original draft: L.M.; Writing – review & editing: L.M., O.C.M., S.P., D.C., and K.D.B.; Supervision: O.C.M., D.C., and K.D.B.; Project coordination: D.C. and K.D.B.; Funding acquisition: O.C.M. and K.D.B.

## Supplementary tables

**Figure S1.**
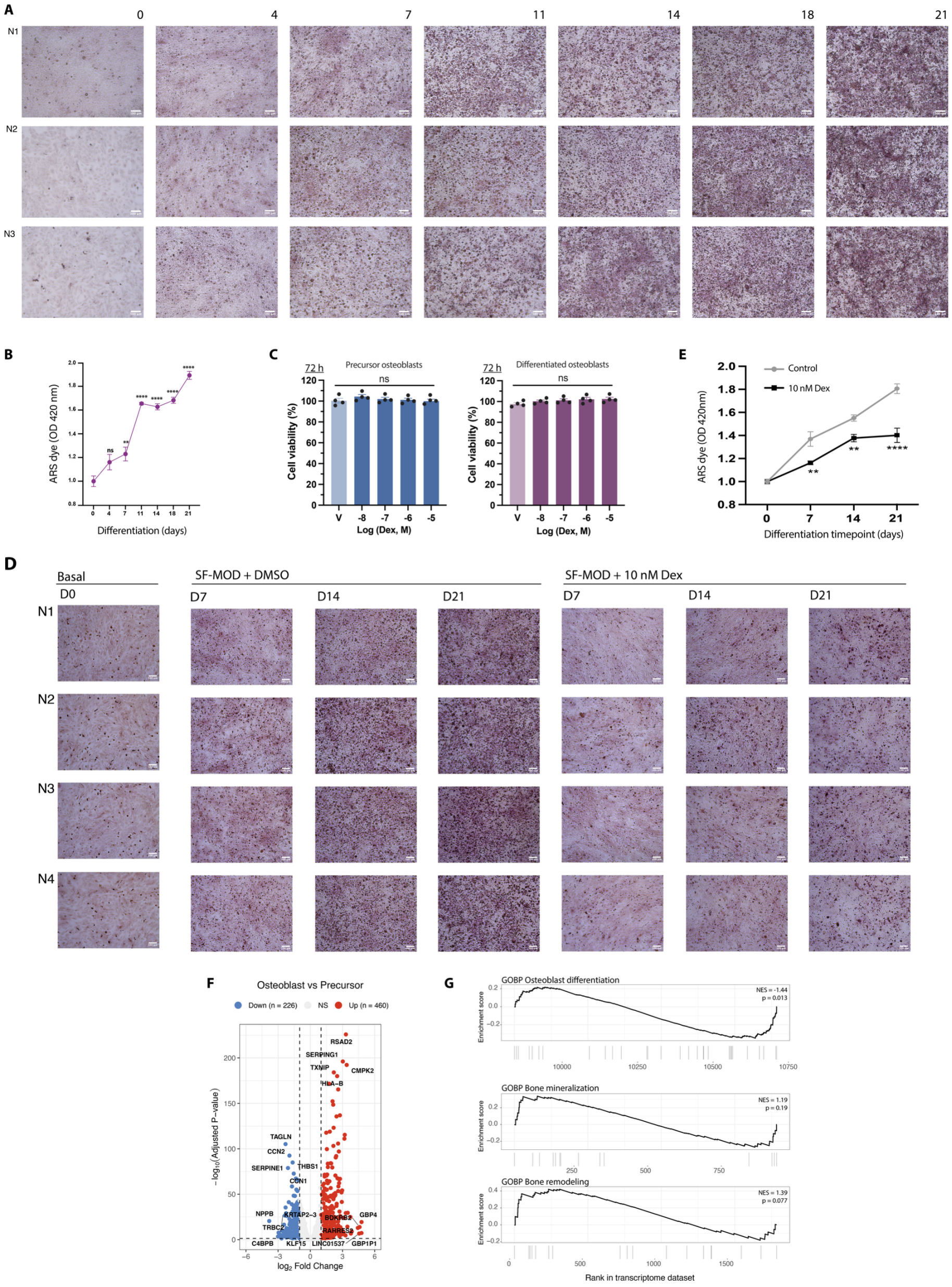
Differentiation of hFOB1.19 cells using the steroid-free differentiation cocktail yields differentiated osteoblasts by day 14. (**A**) Brightfield images (scale bar = 10 µM) of additional biological replicates (total n=3, complements images Fig. 1B). Mineralized monolayers following Alizarin Red S (ARS) staining (n=3) at indicated time points from confluent precursors (day 0) to mineralized monolayers (day 4 to 21). (**B**) Quantification of ARS staining after dye elution from day 0 to day 21 (n=4: mean +/- SEM). (**C**) Bar chart of cell viability of precursor cells (left) and differentiated osteoblasts (right) following 72h treatment with a concentration range of Dex (10 nM to 10 µM) or vehicle. (**D**) Brightfield images (scale bar = 10 µM) of mineralized monolayers following Alizarin Red S (ARS) staining (n=4) at indicated time points, differentiated with SF-MOD supplemented with 10 nM Dex or DMSO. (**E**) Quantification of ARS staining after dye elution of cultures differentiated with SF-MOD supplemented with 10 nM Dex or DMSO (n=4: mean +/- SEM). (**F**) Volcano plot of transcriptomics analysis (p_adj_ < 0.05, abs(Log_2_FC) > 1) of differentiated osteoblasts (day 14) vs precursor cells (both cultured devoid of steroids) (n=4) (**G)** GSEA running score plots for selected bone-associated gene sets Figure 1F. Statistical analysis was performed in GraphPad Prism 10, using one-way ANOVA with Dunnett’s post-hoc testing (B, C, E). RNAseq data were analyzed in RStudio using DESEQ2 (F-G), GSEA statistics where calculated with fGSEA. Statistical abbreviations: ns, not significant; * : p < 0.05, ** : p < 0.01, *** : p < 0.001, **** : p < 0.0001.

**Figure S2.**
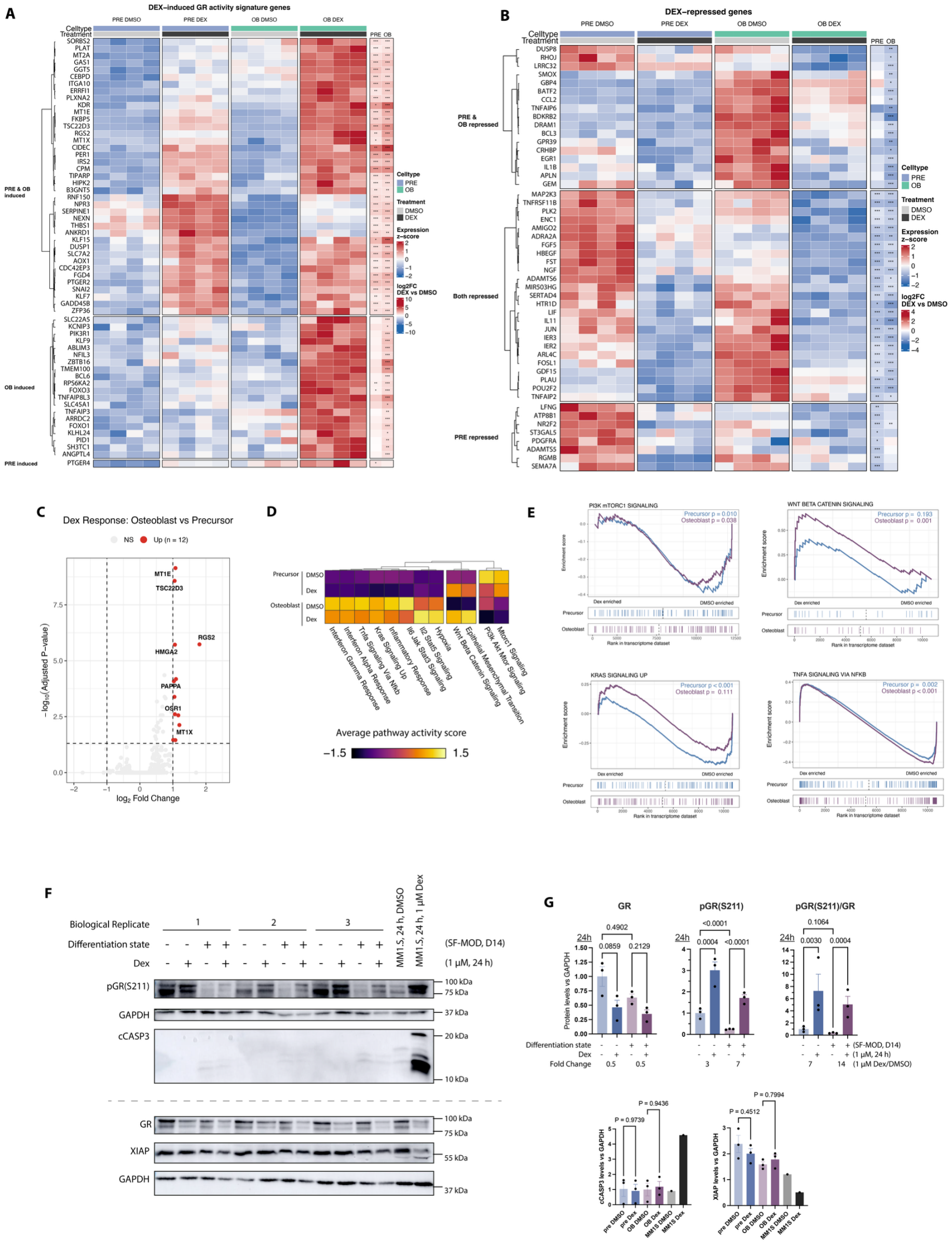
GR activity is enhanced during osteoblast differentiation. (**A**) Heatmap of Dex-induced GR activity signature genes (60 top regulated genes) across precursor and osteoblast shared, osteoblast unique, and precursor unique. To the right of the heatmap Log2FC and statistics are included as per the DESEQ2 analysis. (**B**) Heatmap of Dex inhibited genes (50 top regulated genes) across precursor and osteoblast shared, osteoblast unique, and precursor unique. To the right of the heatmap Log2FC and statistics are included as per the DESEQ2 analysis. (**C**) Top osteoblast differentiation-affected genes that are additionally regulated by Dex treatment (extended data from Fig. 1B-G, n=4) (**D**) Pathway activity analysis of gene sets associated with Dex treatment and osteoblast differentiation. (n=4) (**E**) GSEA of selected pathways with precursor osteoblasts (blue) and differentiated osteoblasts (purple). (**F**) Western analysis of precursor and osteoblast cells to characterize GR protein and apoptotic markers. (n=3) (**G**) Barplots showing quantification of Western analysis (from F) (n=3). RNA-seq data were analyzed in RStudio using DESEQ2 (A-B), genes were termed significant if p_adj_<0.05 (A-B). GSEA statistics were calculated with fGSEA. Statistical abbreviations: ns, not significant; * : p < 0.05, ** : p < 0.01, *** : p < 0.001, **** : p < 0.0001.

**Figure S3.**
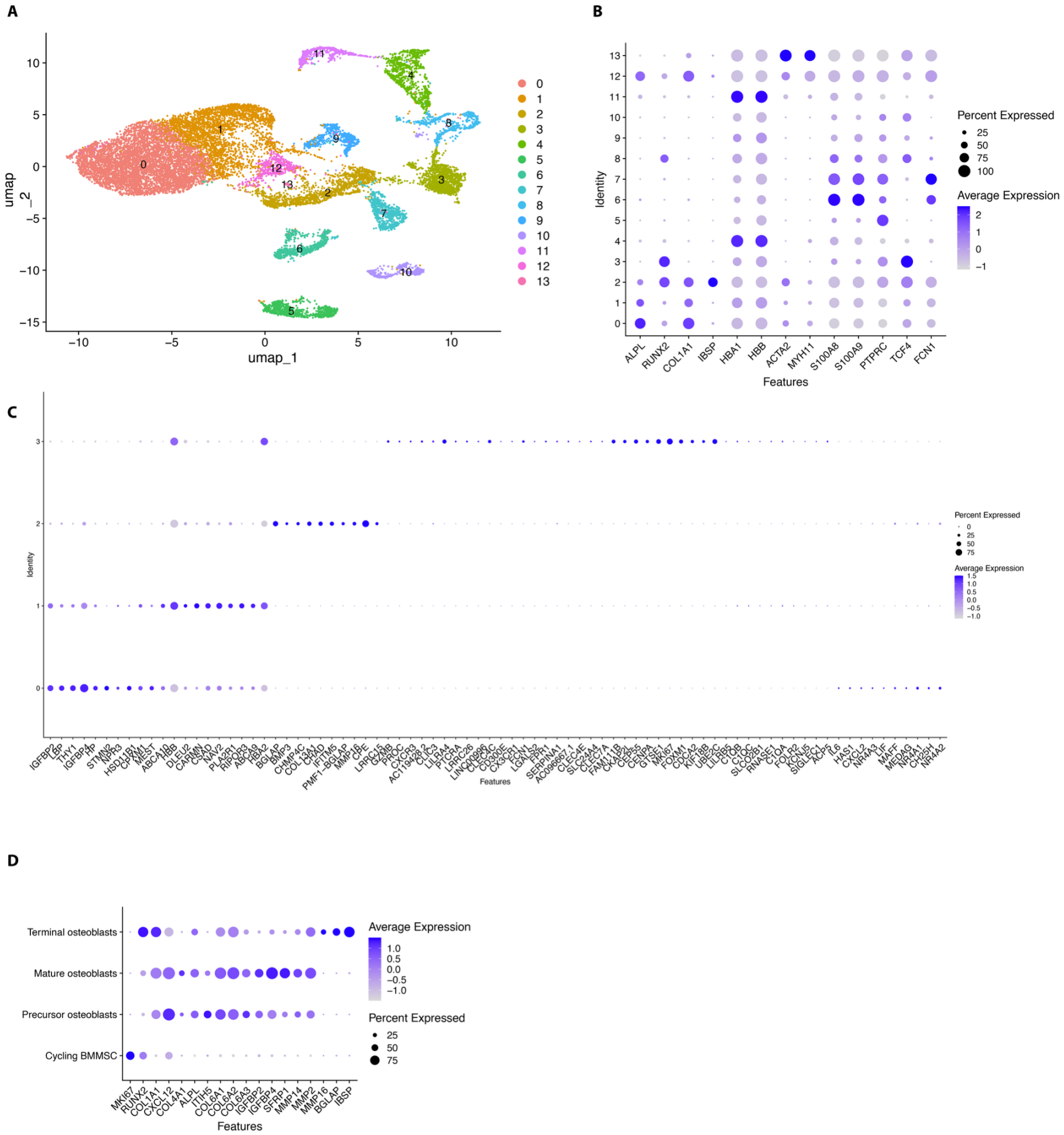
Osteoblast-focussed processing of femoral head scRNA-seq data. **(A)** UMAP representation of integrated scRNA-seq data, showing transcriptionally distinct cellular clusters. **(B)** Dot plot of canonical marker genes used for cluster annotation and contaminant filtering. Dot size indicates the percentage of cells expressing each gene, while color intensity indicates average expression. **(C)** Expression of osteoblast lineage-associated genes across identified cellular populations. Dot size indicates the percentage of expressing cells and color indicates average expression. **(D)** Expression of osteoblast differentiation markers across cycling bone marrow mesenchymal stromal cells (BMMSCs), precursor osteoblasts, mature osteoblasts, and terminal osteoblasts. Dot size indicates the percentage of expressing cells and color indicates average expression. Single-cell data were analysed with the Seurat package.

**Figure S4.**
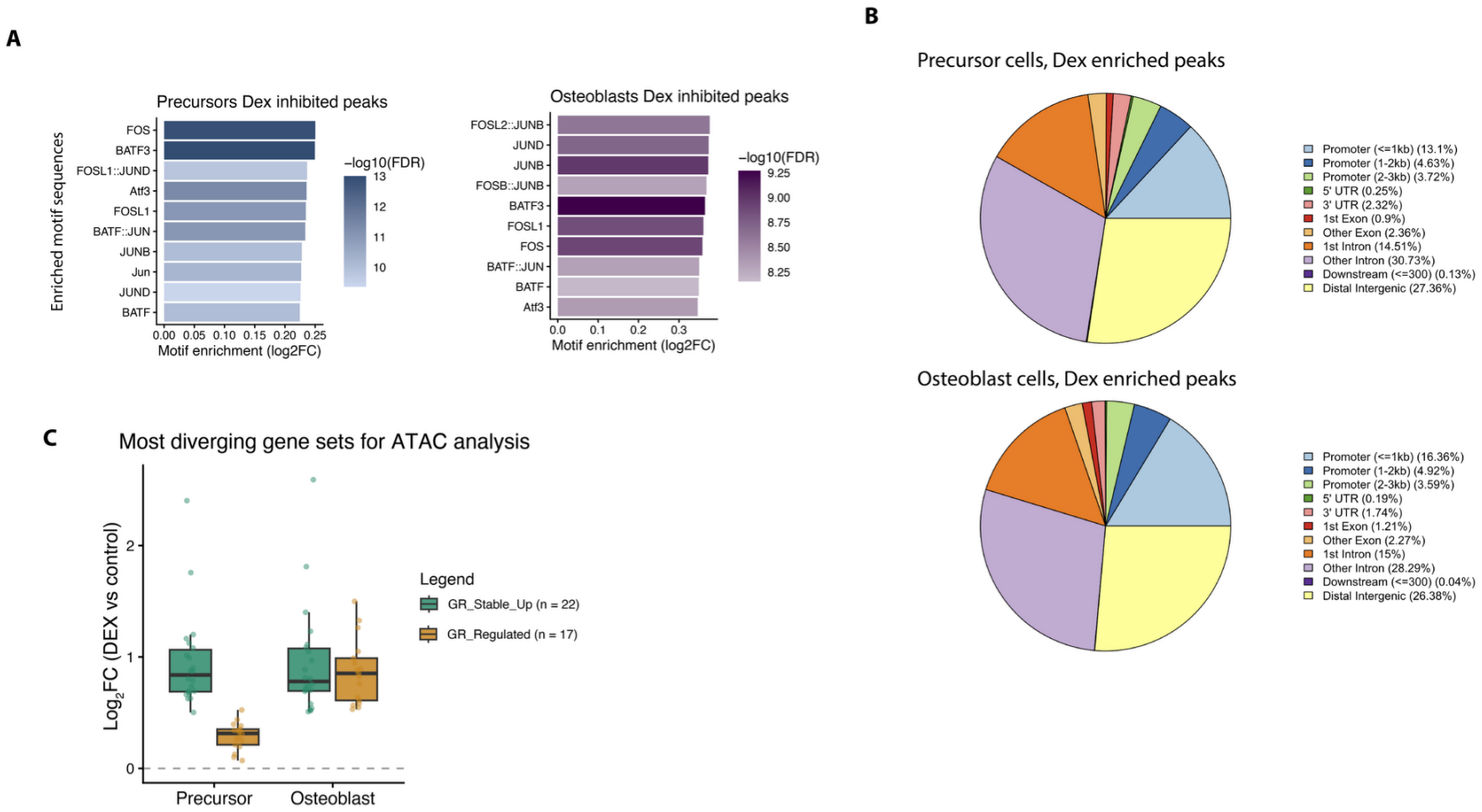
Dex shapes chromatin accessibility irrespective of cell state. (**A**) Raw peak accessibility density distributions for Dex versus DMSO. The dashed line indicates the abs(log2FC) threshold (0.58) used for enrichment analysis. (**B**) Enriched sequence motifs identified in Dex-repressed peaks using the JASPAR 2024 motif database (FDR < 0.05). (**C**) Genomic annotation of regions containing Dex-enriched accessible peaks. (**D**) Gene subsets used for accessibility analyses, including GR activity signature genes, differentiation-stable, and differentiation-unique GC-responsive genes.

**Figure S5.**
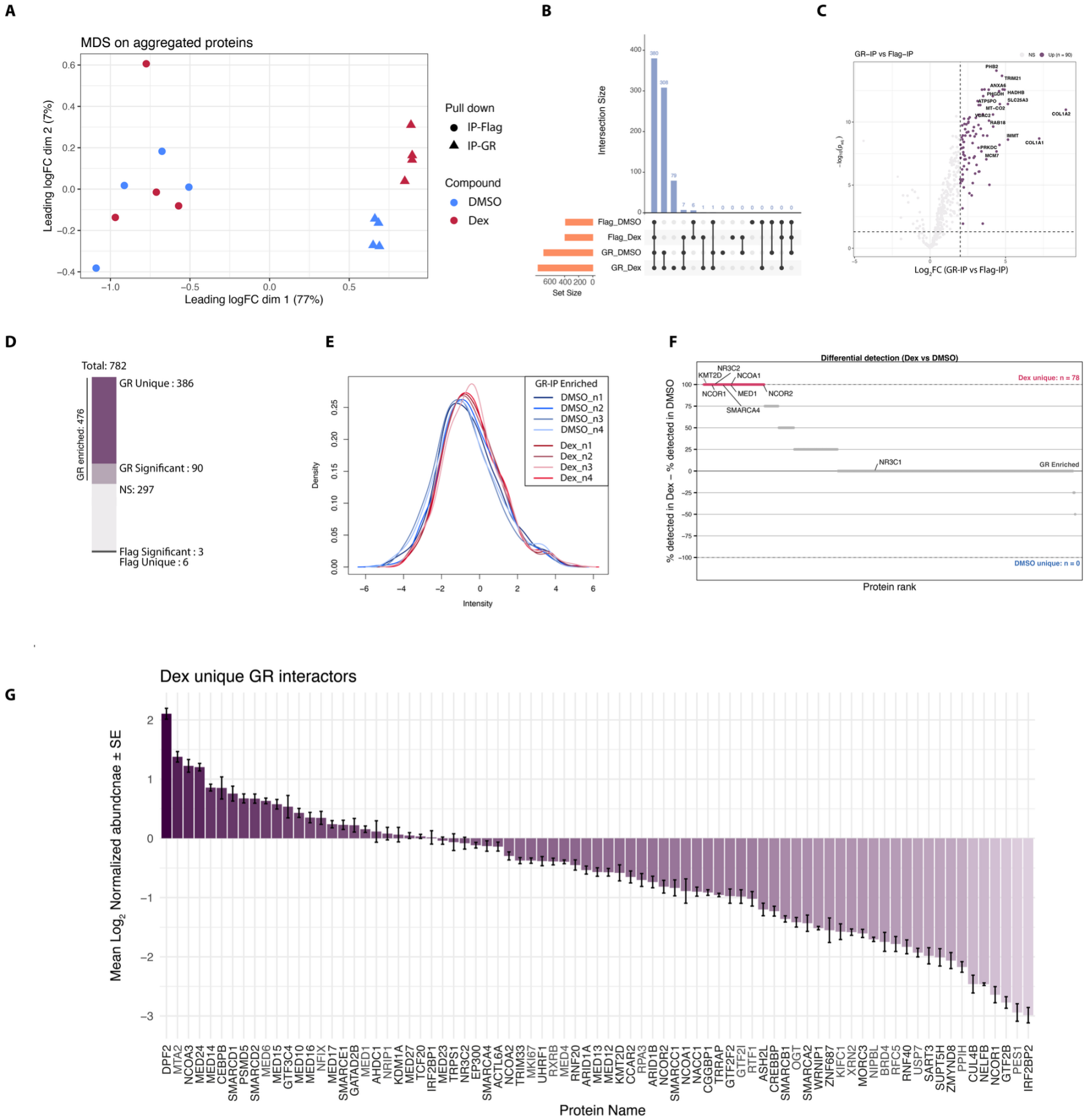
Dex increases interaction between GR and co-regulatory complexes in differentiated osteoblasts. **(A)** Multidimensional scaling (MDS) plot showing the relationship between samples included in the GR RIME. Samples are colored according to treatment and immunoprecipitation condition. **(B)** Upset plot showing the overlap and unique distribution of proteins identified across GR-IP and FLAG-IP samples under DMSO and Dex treatment conditions. Horizontal bars indicate the total number of proteins detected per condition, while vertical bars indicate the size of shared protein intersections. **(C)** Volcano plot of proteins enriched in GR-IP relative to FLAG-IP. Significantly enriched proteins are highlighted in red and labeled with corresponding gene names. Dashed lines indicate significance and fold-change thresholds. (**D**) Enrichment bar chart showing the distribution of detected proteins into GR:DMSO unique, GR/Flag:DMSO significantly enriched, and not significantly (NS) enriched for GR:DMSO vs Flag:DMSO, with GR-enriched proteins being the combination of GR:DMSO unique and GR:DMSO vs Flag:DMSO significantly enriched proteins (**E**) Density distribution of normalized protein abundance values across all GR-IP samples following filtering, demonstrating comparable signal distributions between experimental conditions. **(F)** Missingness plot showing the ratio of samples for which the protein was detected in 4/0 (Dex/DMSO missing from GR:DMSO samples; y = 100) to 4/4 (Dex/DMSO, no missingness; y = 0) to 0/4 (Dex/DMSO, missing from GR:Dex samples; y = -100). **(G)** Differential protein abundance analysis of GR:Dex-unique proteins. Bars represent the mean log2 normalized protein abundance (mean +/- SEM, n=4).

**Figure S6.**
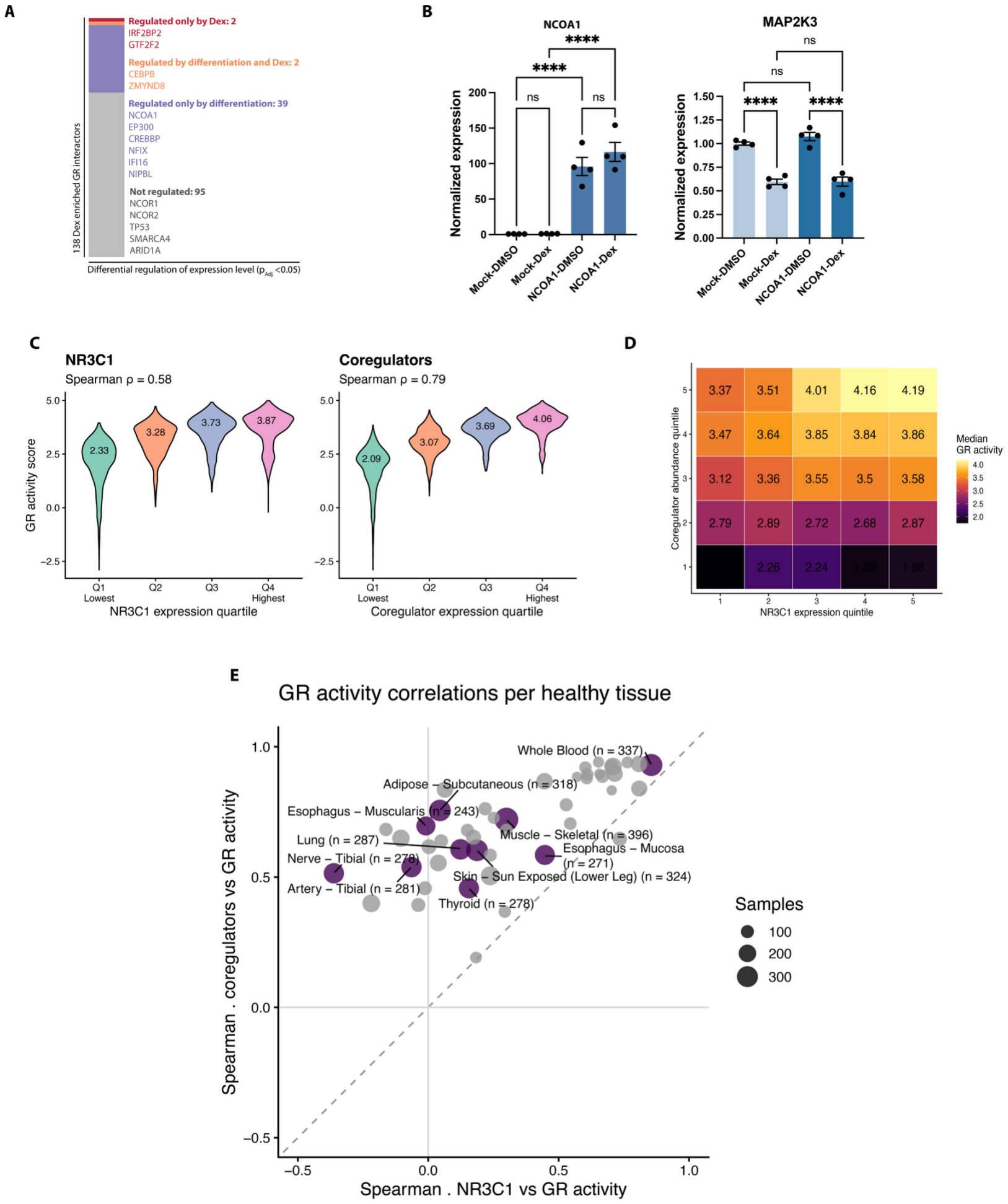
Osteoblast differentiation increases GR coregulator expression, a key determinant of GR activity. **(A)** Stacked bar chart with all 138 Dex-enriched GR interactors, categorized according to whether they are regulated by different determinants and showing representative candidates per category (n = 4; osteoblasts vs. precursors; 100 nM Dex vs. DMSO for 6 h; p_adj_ < 0.05). **(B)** Barplot showing the normalized expression of selected targets following NCOA1 overexpression in precursor osteoblasts and 100nM Dex or DMSO treatment for 6h. Results were analyzed in CFX Maestro software with YWHAZ, HPRT1, and PPIA as reference genes (n=4, data represented as mean +/- SEM, with each dot representing a biological replicate). **(C)** Violin plots showing the distribution of GR activity scores stratified by *NR3C1* expression quartiles (left) or coregulator module expression quartiles (right). **(D)** Heatmap showing the average GR activity signature stratified by *NR3C1* expression quantiles and coregulator module expression quantiles across pan-tissue GTEx samples. (**E**) Scatter dotplot showing Spearman correlation coefficients for tissues from GTEx database (tissue sets larger then 30 samples) of GR activity signature expression and coregulator expression or *NR3C1* expression. Statistical abbreviations: ns, not significant; * : p < 0.05, ** : p < 0.01, *** : p < 0.001, **** : p < 0.0001.

**Table S1.**
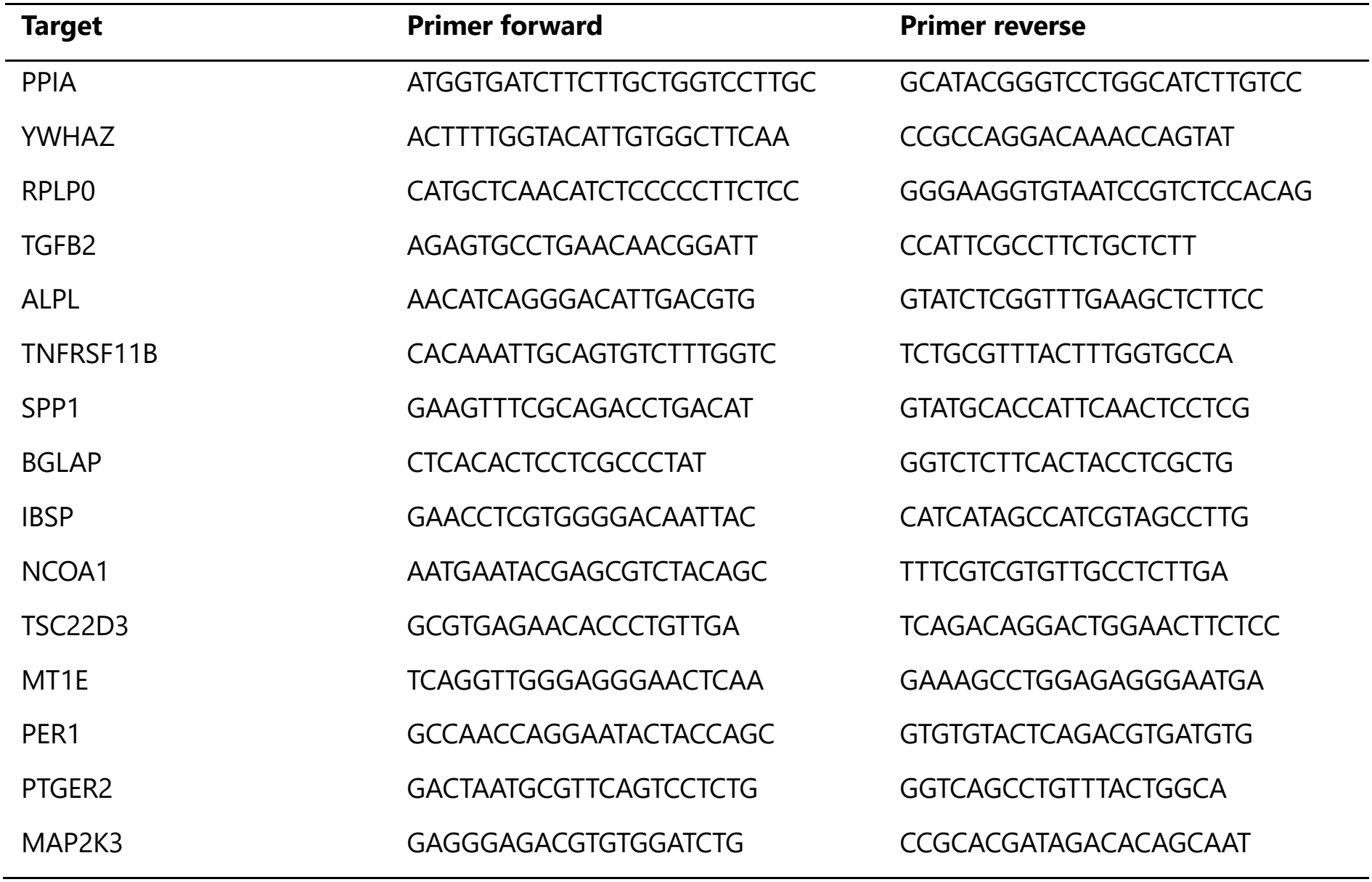
qPCR primer sequences.

**Table S2.** MySigDb geneset terms.

| **Figure** | **Term** | **ID** |
|---|---|---|
| 1 | Osteoblast Differentiation | GOBP_OSTEOBLAST_DIFFERENTIATION |
| 1 | G2M Checkpoint | HALLMARK_G2M_CHECKPOINT |
| 1, S2 | MTORC1 Signalling | HALLMARK_MTORC1_SIGNALING |
| 1 | Bone Mineralisation | GOBP_BONE_MINERALIZATION |
| 1, S2 | Inflammatory response | HALLMARK_INFLAMMATORY_RESPONSE |
| 1, S2 | IL6 Jak Stat3 Signalling | HALLMARK_IL6_JAK_STAT3_SIGNALING |
| 1, S2 | TNFa signalling via NFKB | HALLMARK_TNFA_SIGNALING_VIA_NFKB |
| 1 | Bone Remodeling | GOBP_BONE_REMODELING |
| 1, S2 | Interferon Alpha Response | HALLMARK_INTERFERON_ALPHA_RESPONSE |
| S2 | PI3K mTOR signaling | HALLMARK_PI3K_AKT_MTOR_SIGNALING |
| S2 | Epithelial Mesenchymal transition | HALLMARK_EPITHELIAL_MESENCHYMAL_TRANSITION |
| S2 | Wnt Bcatenin signaling | HALLMARK_WNT_BETA_CATENIN_SIGNALING |
| S2 | Hypoxia | HALLMARK_HYPOXIA |
| S2 | IL2 Jak Stat5 signaling | HALLMARK_IL2_STAT5_SIGNALING |
| S2 | KRAS Signaling Up | HALLMARK_KRAS_SIGNALING_UP |
| S2 | Interferon Gamma Response | HALLMARK_INTERFERON_GAMMA_RESPONSE |

**Table S3.** Primary antibodies.

| **Target** | **Species** | **Catalog number** | **Source** |
|---|---|---|---|
| GR | Mouse | sc-393232 | Santa Cruz Biotechnology |
| pGR(Ser 211) | Rabbit | 4161S | Cell Signaling |
| XIAP | Rabbit | 2045 | Cell Signaling |
| cCASP3 | Rabbit | 9664 | Cell Signaling |
| GAPDH | Mouse | MA5-15738 | Thermo Fischer |

